# Transgressive expression and temperature effects identify genes explaining *Arabidopsis* interspecific endosperm barriers

**DOI:** 10.64898/2026.12.09.772245

**Authors:** Ida V. Myking, Renate M. Alling, Anders K. Krabberød, Karina S. Hornslien, Anne K. Brysting, Paul E. Grini

## Abstract

In flowering plants, reproductive isolation can be achieved by seed-based hybridization barriers, leading to inviable hybrid seeds. Seed inviability is commonly attributed to improper development of the endosperm, the nutritive tissue surrounding the embryo, but the genetic networks responsible for raising said barriers have yet to be identified. We here investigated gene expression in seeds from two intraspecific hybrid crosses between three *Arabidopsis* species, displaying opposite endosperm barrier phenotypes. We identified several transgressively expressed genes regulated in opposite directions in hybrids, correlating to the observed opposite barrier phenotypes. Among them were genes known to regulate endosperm cellularization, such as *AGAMOUS-LIKE62* and *MINISEED3*. Further, imprinted genes have long been recognized to have a role in endosperm barrier maintenance, and we demonstrate a correlation between most parentally biased genes in the hybrids and differential expression between the parental species. Raising the temperature by only 8 °C significantly shifted the timing of endosperm cellularization in *A. thaliana* x *A. lyrata* hybrid seeds, concurrent with an upregulation of transgressively expressed genes. We here also demonstrate allele specific expressional changes in hybrids upon temperature variation. Our results suggest several likely candidate genes for endosperm-based hybrid barrier maintenance, and demonstrate an intriguing effect of temperature change on gene expression and barrier strength.

## Introduction

The seed of flowering plants develops after double fertilization and consists of three genetically distinct tissues. The mature male gametophyte carries two sperm cells, which upon delivery to the female gametophyte by the pollen tube, will fertilize the egg cell and the central cell (Lord and Russell 2002; Yadegari and Drews 2004; Hamamura et al. 2012). The fertilized egg cell develops into the embryo, a diploid tissue with equal genomic contributions from the parents (Goldberg et al. 1994). The central cell is diploid and develops into the endosperm upon fertilization by the other sperm cell, creating a triploid tissue with two maternal and one paternal copy of the genome (Li and Berger 2012). Both fertilization products develop in a synchronized manner enclosed within the seed coat, a maternal, sporophytic tissue (Hehenberger et al. 2012). In *Arabidopsis* species, the endosperm undergoes several rounds of free nuclear divisions without cytokinesis during early seed development, resulting in a coenocyte (Olsen 2004). The mother plant will provide both embryo and endosperm with nutrients during this stage, as the endosperm functions as a nutrient sink. An important developmental transition in seed development is the cellularization of the endosperm, as the endosperm then switches to function as the main nutritional source for the embryo. This transition is vital for seed survival, and causes of seed inviability are often attributed to misregulation of endosperm developmental timing (Lafon-Placette and Köhler 2014).

A well-described regulator of developmental transitions in *Arabidopsis* is the Polycomb repressive complex 2 (PRC2), a complex that catalyzes deposition of trimethylation of Lysine 27 on the tails of histone 3 units (H3K27me3) (Godwin and Farrona 2022). In gametophyte and seed development, a specific PRC2 complex including FERTILISATION INDEPENDENT SEED 2 (FIS2), termed FIS-PRC2, is considered one of the most important regulatory components (Bouyer et al. 2011; Köhler and Lafon-Placette 2015). Mutation of FIS-PRC2 subunits leads to ectopic endosperm proliferation without fertilization in addition to delayed endosperm cellularization, demonstrating its importance in regulation of endosperm development (Ohad et al. 1996; Chaudhury et al. 1997; Luo et al. 1999; Köhler et al. 2003). Among target genes regulated by the FIS-PRC2 complex are components of the HAIKU-pathway, *MINISEED3*/*WRKY10* (*MINI3*) and *HAIKU2* (*IKU2*), both shown to promote endosperm proliferation, and downregulated right before cellularization (Garcia et al. 2003; Luo et al. 2005). Mutants of both these genes display precocious cellularization phenotypes. In addition, several members of the MADS-box Type I transcription factors (TFs) have been shown to be regulated by the FIS-PRC2 complex (Zhang et al. 2018). Typically enriched in the endosperm, some members of this TF family have been shown to be important for endosperm development, such as *AGAMOUS-LIKE 62* (*AGL62*), also displaying an early cellularization phenotype when mutated (Kang et al. 2008).

Given the triploid genotype of the endosperm, tight regulation of gene expression is vital to ensure the correct gene dosage. A way this is achieved in this tissue is through genomic imprinting, resulting in allele-specific expression in a parent-of-origin dependent manner (Scott et al. 1998; Gehring and Satyaki 2017). Genomic imprinting is achieved by deposition of different epigenetic marks in the gametes prior to fertilization, either by DNA or histone methylation, which can be inherited through generations of cell (or nuclear) division (Feil and Berger 2007). Thus, imprinting leads to either maternally expressed genes (MEGs) or paternally expressed genes (PEGs). The FIS-PRC2 complex can be involved in establishing imprints, and does so to one of its own subunits, *MEDEA* (*MEA*), silencing its paternal allele (Gehring et al. 2006). MADS-box Type I TFs are also among imprinting targets of FIS-PRC2, where the most famous example is the PEG *PHERES1* (*PHE1*) (Köhler et al. 2005). PHE1, in turn, regulates *MINI3* and also interacts with AGL62 (Walia et al. 2009; Batista et al. 2019). Although *PHE1* seems to be important in regulating endosperm development, *A. thaliana phe1* mutants display no seed phenotype, possibly due to high redundancy within the MADS-box TFs (Bramsiepe et al. 2023).

Interspecific hybrid crosses between *Arabidopsis* species result in hybrid barrier phenotypes dependent on cross-direction. Crossing *A. arenosa* to *A. lyrata* results in either late or precocious cellularization of the endosperm, depending on what species serves as the mother (Lafon-Placette et al. 2017). The same two phenotypes have also been described for crosses involving *A. thaliana* and *A. arenosa* or *A. lyrata* pollen donors (Bjerkan et al. 2023). Seed-based post-zygotic hybridization barriers are considered significant in angiosperm speciation, where endosperm defects are widely accepted as causative for the inviability of hybrid seeds, as endosperm-defects are observed in hybrids between a large variety of species (Coughlan 2023). Genetic as well as environmental factors have been shown to influence the strength of the endosperm-based post-zygotic barrier. Using different accessions can, for instance, either ameliorate or exaggerate the barrier between *A. thaliana* and *A. arenosa* (Burkart-Waco et al. 2012; Bjerkan et al. 2020), and elevating the post-fertilization temperature has an antagonistic effect on hybrid seed viability of *A. thaliana* x *A. arenosa* compared to *A. thaliana* x *A. lyrata* crosses (Bjerkan et al. 2023). Manipulating the ploidy of either cross partner has long been known to have an effect on hybrid endosperm phenotypes (Walia et al. 2009; Bjerkan et al. 2020), where the lack of reciprocal effects has been suggested to attribute to effects of dysregulated imprinted genes. In fact, several imprinted genes, including *PHE1*, show reactivation of imprinted alleles in hybrid contexts. Using *A. thaliana* with a *phe1* or *agl62* background can exert an alleviating effect on germination when *A. arenosa* is the pollen donor (Josefsson et al. 2006; Walia et al. 2009; Bjerkan et al. 2020).

Here, we aimed to investigate the genetic basis of the endosperm-based hybrid barrier between *A. thaliana* mothers and *A. arenosa* and *A. lyrata* pollen donors. We report differentially expressed genes uniquely regulated in seeds of both hybrids compared to the homozygous parental crosses, with antagonized expression patterns correlating to the opposite endosperm phenotypes observed in the two hybrids. We further demonstrate a temperature effect on the timing of endosperm development in *A. thaliana* x *A. lyrata* seeds, and report a temperature effect on the expression of several hybrid response genes known to have an effect on the regulation of seed size and endosperm cellularization. Dysregulation of imprinted genes as well as parental biases in these hybrids are here shown to largely correlate with the native expression differences between the parental species, and we demonstrate that the temperature effect on gene expression can manifest as allele-specific effects. Taken together, these results suggest several genetic pathways to be important for barrier control and demonstrate an effect of temperature variation on the phenotype of hybrid barrier endosperm.

## Materials and methods

### Plant handling and growth conditions

Wild type and mutant *A. thaliana* accessions used in this study included Col-0 and *agl35-1* (SALK_033801) and were obtained from the Nottingham Arabidopsis Stock Center (NASC). *A. arenosa* individuals used were from population MJ09-4, originating from Nízke Tatry Mts.; Pusté Pole (N 48.8855, E 20.2408). *A. lyrata* plants were of subsp. *petraea*, population MJ09-11, originating from lower Austria, street from Pernitz to Pottenstein (N 47.9190, E 15.9755) (Jørgensen et al. 2011; Lafon-Placette et al. 2017; Bjerkan et al. 2020, 2023; Bramsiepe et al. 2023). All plants were grown in a 16/8h light/dark cycle at 18 °C. Seeds were surface sterilized prior to sowing out with 70 % ethanol, bleach (20% chlorine, 0.1% Tween20) and wash solution (0.001% Tween20) before being transferred to Petri dishes containing MS growth medium with 2 % sucrose (MS-2) (Murashige and Skoog 1962). Seeds sown out were stratified at 4 °C for 3 (*A. thaliana*) or 10 days (*A. arenosa*, *A. lyrata,* and hybrids).

For crosses including *A. thaliana* as the maternal parent, unopened flower buds were emasculated 2 days prior to pollination to avoid self-fertilization. Plants serving as seed mothers were placed in growth chambers holding 18 °C or 26 °C immediately after pollination. Germination assays were performed for seeds from *A. thaliana* selfed crosses developed at 26 °C and 14 °C, where germinated seeds were scored by root protrusion after three weeks on MS-2 plates (SData 1), but due to low germination rate at 14 °C, 18 °C was chosen as the lowest temperature in this study (Bjerkan et al. 2023). Developing seeds were harvested by dissecting the silique using a needle and a stereomicroscope and mounted on a microscopy slide or collected in MagNA-lyser Green Beads Tubes (Roche) and flash-frozen in liquid nitrogen for RNA extraction.

### DNA isolation and genotyping

DNA isolation was performed from leaf tissue using the ChargeSwitch gDNA Plant Kit (Invitrogen) according to the manufacturer’s protocol. Genotyping of the *agl35-1* mutant allele and *AGL35* WT allele was performed by multiplex polymerase chain reaction (PCR) using Taq polymerase and Standard Taq buffer (NEB), or with KAPA 3G plant DNA polymerase and KAPA Plant PCR buffer (KAPA Biosystems), both as described by the manufacturer. Primers amplifying the WT allele were 5’-TGCTTAATTCCAACAATCAGATCTTCT (forward primer) and 5’-CCGAAGAAGAACCCATCTCAACCA (reverse primer), while the forward primer together with primer 5’-ATTTTGCCGATTTCGGAAC (LBb1.3, SALK) amplifies the mutant allele.

### Microscopy

Feulgen staining was performed using Schiff’s reagent (Sigma Aldrich) before fixation and embedding in London Resin (LR) white and mounted on a microscopy slide (Braselton et al. 1996). Feulgen-stained seeds were analysed using an Andor Dragonfly spinning disc confocal microscope and a Zyla4.2 sCMOS camera, excitation 488 nm/emission 500 to 600 nm. For embryo development staging, seeds were harvested and mounted on a microscopy slide in a clearing solution composed of chloral hydrate and glycerol (Grini et al. 2002). Embryo stages were analysed using a Zeiss Axioplan Imaging2 microscope and an Axio cam HDR camera. All images were processed using ImageJ Fiji software.

### RNA isolation, library preparation, and sequencing

RNA was extracted from flash-frozen whole seeds using the Plant Total RNA kit (Sigma-Aldrich), protocol A. On-column DNase digestion was performed as suggested in the manual, using the DNase I Digestion Set (Sigma Aldrich). The RNA was quality-checked using an RNA 6000 chip and 2100 Bioanalyser (Agilent Technologies) and Qbit (Life Technologies) as described by the manufacturer.

Libraries were prepared for sequencing using the TruSeq RNA library prep kit (Illumina) and sequenced with Illumina Novaseq, 150 bp paired end using 1/4 S4 flow cell. Library preparation and sequencing were performed by the Norwegian Sequencing Centre (NSC; https://www.sequencing.uio.no/).

### Bioinformatics

Trimming of paired-end reads was performed using Cutadapt with Trimgalore (Martin 2011; Krueger 2015) with default parameters, and mapping was performed using STAR (Dobin et al. 2013) with default parameters. Homozygous samples were mapped to their respective reference genomes: *A. thaliana* (GenBank accession GCA_000001735.2; TAIR10) from The Arabidopsis Information Resource, and *Arabidopsis lyrata* ssp. *petraea* (GenBank accession GCA_026151145.1) and *Arabidopsis arenosa* (GenBank accession GCA_026151155.1) from (Bramsiepe et al. 2023). A combined genome of *A. thaliana* and *A. arenosa* as well as *A. thaliana* and *A. lyrata* was created using STAR as a reference for mapping hybrid samples. Homozygous samples were also mapped to the combined reference to identify any genes with a preference for the incorrect genome during mapping. The processing of reads is summarized in SData 1.

Differentially expressed genes were identified using *DESeq2* (Love et al. 2014) with R version 4.4.2 (R Core Team 2025). Only genes with an ortholog between the parental species with a 1:1 relationship were analysed (Bramsiepe et al 2023), and mapped reads from orthologs in hybrid samples were merged prior to analysis. Genes were considered significantly differentially expressed with an adjusted p-value (p.adj) < 0.05. For identification of hybrid response genes, differential expression analysis was performed between *A. thaliana* x *A. arenosa* (*A.t* x *A.a*) and each parental control sample set in two separate analyses, and between *A. thaliana* x *A. lyrata* (*A.t* x *A.l*) and each parental control sample set in two separate analyses. For temperature effect analysis, each hybrid sample set at 26 °C was compared to the sample set from 18 °C within the same hybrid. Pairwise comparisons were also conducted for each parental control sample set: *A. thaliana* 26 °C vs 18 °C, *A. arenosa* 26 °C vs 18 °C and *A. lyrata* 26 °C vs 18 °C.

For analysis of parental expression biases, mapped read counts from hybrid samples were normalized by dividing the total number of mapped reads within each replicate on the average number of reads within a replicate for each cross (four replicates in each cross). Maternal reads were halved to account for the 2:1 maternal to paternal genome ratio in the endosperm, and a pseudocount of 1 was added to genes with 0 mapped reads within each replicate. Mapping preferences for each ortholog pair were calculated from mapping reads from homozygous samples to the hybrid genomes, and any ortholog pair failing to map to its respective origin genome with a preference of at least 5-fold compared to the “false” parent was excluded from further analysis (Hornslien et al. 2019). Mitochondrial and chloroplast genes were also excluded from the analysis. The R package *Limma* (Ritchie et al. 2015) was utilized to compute the fold-change expression difference of each ortholog in the hybrids and p.adj. An ortholog pair was considered paternally biased if the log_2_ fold change was < -1 and p.adj < 0.05. An ortholog pair was considered maternally biased if the log_2_ fold change was > 1 and p.adj < 0.05, and the gene had at least 8-fold enrichment in the endosperm compared to all other seed tissues (Belmonte et al. 2013; Martin et al. 2026). An ortholog pair was considered biparentally expressed (BEG) if the log_2_ fold change was between 0.5 and -0.5, and the p.adj > 0.05. Genes with a p.adj > 0.05 with a log_2_ fold change > 0.5 or < -0.5 were considered weakly biased. ‘Low expression’ was defined as genes with below 100 total mapped reads within a cross, or less than 20 reads within a replicate (Hornslien et al. 2019). Plots were generated in R using *ggplot2* (Wickham 2016*), ggpubr* (Kassambara 2025), *dplyr* (Wickham et al. 2023) and *pheatmap* (Kolde 2025). All gene names and descriptions were obtained from Araport11 (Cheng et al. 2017).

### Supplementary data resources

All scripts and SData files can be obtained at https://github.com/PaulGrini/Myking_et_al.

All sequences generated in this study have been deposited to the National Center for Biotechnology Information Sequence Read Archive (https://www.ncbi.nlm.nih.gov/sra) with project number PRJNAxxxxxx.

## Results

### Genes regulating endosperm cellularization and seed size are transgressively expressed in hybrid seeds

In order to identify genes that are differentially expressed between hybrids and their parents, here termed hybrid response genes, we generated transcriptome data from globular embryo stage seeds, a time point corresponding to right before the endosperm initiates cellularization in *Arabidopsis* species (Hehenberger et al. 2012). *A. thaliana* (*A.t*) seeds reach the globular stage at 4 days after pollination (DAP) (Hornslien et al. 2019) and *A. arenosa* (*A.a*) at 9 DAP (Hornslien et al. 2025). The *A. thaliana* x *A. arenosa* (*A.t* x *A.a*) and *A. thaliana* x *A. lyrata* (*A.t* x *A.l*) seeds reach the globular stage at 6 and 7 DAP, respectively (Bjerkan et al. 2023). For *A. lyrata* (*A.l*), the globular stage was determined to be at 12 DAP (SFigure 1, SData 2).

Transcriptome data were produced from *A.t* x *A.a* and *A.t* x *A.l* (hereafter termed “the hybrids”) as well as homozygous crosses for all three species (hereafter termed “parental controls”) (Figure 1A). Mapping was performed using STAR (Dobin et al. 2013) on a combined genome of both parents within each cross, allowing orthologous genes to map to their parental origin. Homozygous control samples from crosses within each species were mapped to their respective genomes. A principal component analysis (PCA) was performed on hybrid samples and parental controls and demonstrated good alignment of the replicates within each cross (SFigure 2).

**Figure 1:**
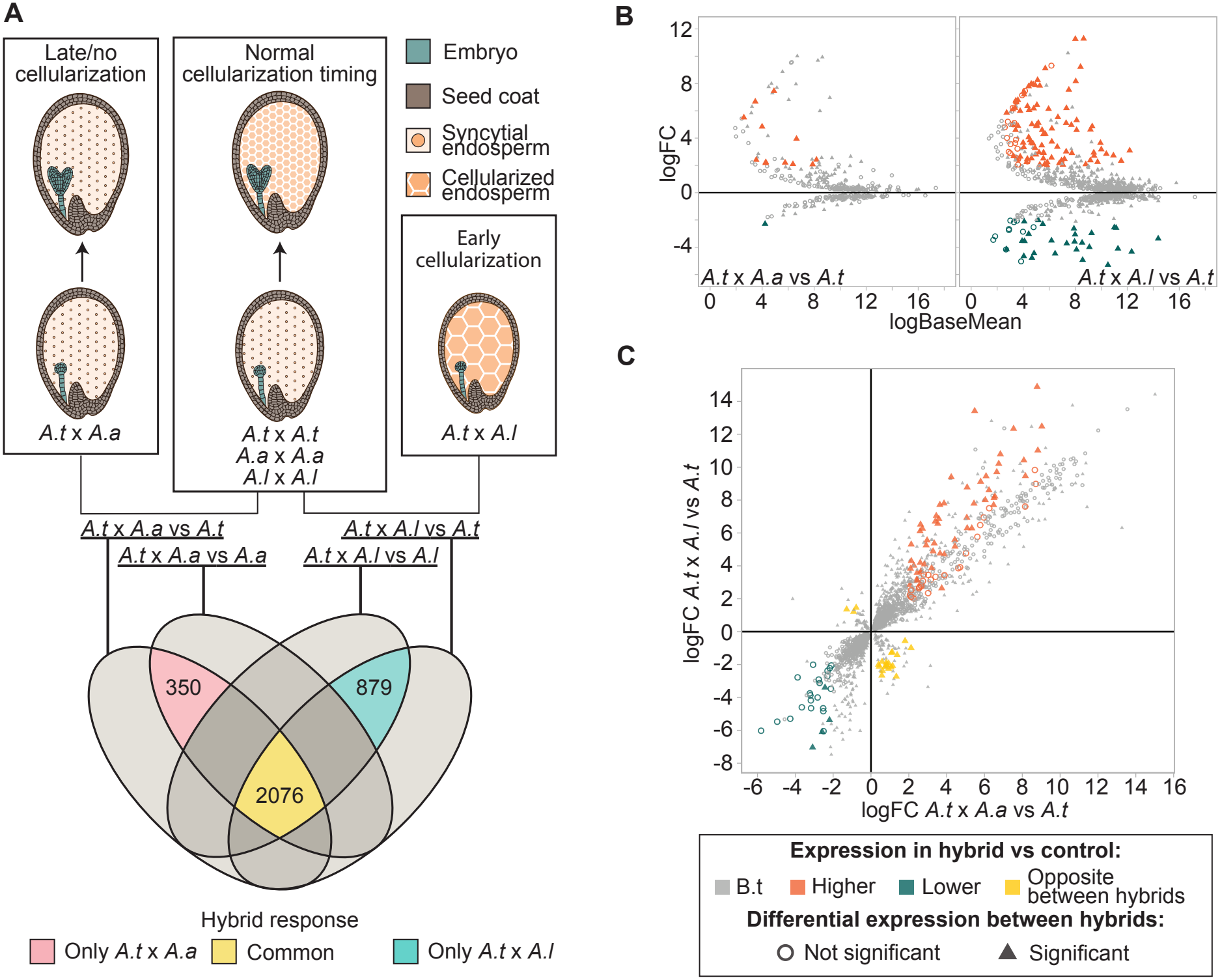
Identification of hybrid response genes in *Arabidopsis*. **A** Crosses between *A. thaliana* (*A.t*) (maternal parent) and *A. arenosa* (*A.a*) or *A. lyrata* (*A.l*) (pollen donors) produce hybrid seeds demonstrating an incomplete hybrid barrier, with antagonistic endosperm cellularization phenotypes: *A.t* x *A.a* shows late or no endosperm cellularization, while *A.t* x *A.l* has precocious cellularization. Differential gene expression analysis between globular stage seeds of these hybrids compared to both their respective parents identified 350 differentially expressed genes unique to the *A.t* x *A.a* hybrid (pink), 879 differentially expressed genes unique to *A.t* x *A.l* (turquoise), and 2,076 genes differentially expressed in both hybrids (yellow), termed hybrid response genes. **B** MA-plots showing hybrid response genes unique to *A.t* x *A.a* (left) and *A.t* x *A.l* (right). Genes up- or downregulated at least 2 log_2_ fold are colored orange (upregulated in the hybrid compared to both parents) or green (downregulated in the hybrid compared to both parents). Genes that are also significantly differentially expressed when comparing the two hybrids with each other are marked with triangles. In total, 13 genes unique to *A.t* x *A.a* and 116 genes unique to *A.t* x *A.l* meet these criteria. Genes outside these criteria are marked grey (B.t, below threshold). **C** Log_2_ fold changes (logFC) of common hybrid response genes (found in both hybrids) are plotted against each other. Commonly upregulated genes appear in the upper right square, while commonly downregulated genes are in the bottom left square. Genes with opposite regulation fall into the upper left or bottom right squares, where those with a difference of at least a log_2_ fold change of one are marked yellow, 22 genes in total. Log_2_ fold changes from comparisons to *A.t* are shown in both B and C; see SFig. 4B and C for plots showing comparisons to the paternal parent for each hybrid.

Two differential expression analyses were run for each hybrid comparing it to each of the parental control samples, using the R package DESeq2 (Love et al. 2014). In addition, a direct comparison between the hybrids was performed (SFigure 3, SData 3). Only genes with known orthologs in a one-to-one relationship between the involved species in each comparison were analysed, a total of 19,902 genes between *A. thaliana* and *A. arenosa*, 19,280 between *A. thaliana* and *A. lyrata*, and 17,732 when comparing all three species (Bramsiepe et al. 2023). Read counts from mapping to both orthologs of each gene within each sample were merged prior to analysis. By comparing the four DESeq2 outputs from analyses between the hybrids and their respective parents, we identified three distinct groups of genes: only regulated in *A.t* x *A.a*, only regulated in *A.t* x *A.l*, and regulated in both hybrids (Figure 1A; SFigure 4A). We identified more differentially expressed genes (DEGs) that were uniquely regulated in *A.t* x *A.l* (879) than in *A.t* x *A.a* (350). This was expected as the barrier phenotype in *A.t* x *A.l* is already visible at this embryo developmental stage (Bjerkan et al. 2023), which is not the case for *A.t* x *A.a*. Furthermore, we identified 2076 DEGs common to both hybrids compared to their respective parents.

Within the first two groups (unique DEGs in each hybrid), only genes regulated at least 2 log_2_ fold-change in the same direction when compared to both parents were considered hybrid response genes. In addition, as the *A.t* x *A.a* and *A.t* x *A.l* hybrids produce opposite endosperm phenotypes (late cellularization and early cellularization, respectively) (Bjerkan et al. 2020, 2023), we also identified DEGs when comparing the two hybrids. A total of 13 genes uniquely regulated in *A.t* x *A.a* and 116 in *A.t* x *A.l* had a log_2_ fold change of at least 2, and were significantly differentially expressed between the hybrids (Figure 1B, SFigure 4B). Among the 2076 genes with differential expression in both hybrids, only genes oppositely regulated in the two hybrids could potentially explain the observed barrier phenotypes. We found 22 genes with an opposite regulation pattern and a log_2_ fold-change difference between the two hybrids, that were also identified as differentially expressed in the direct comparison between the hybrids (Figure 1C, SFigure 4C). In total, 151 hybrid response genes were regulated in a way that makes them candidates for controlling the hybrid barrier in *A.t* x *A.a* and *A.t* x *A.l* seeds (SFigure 5, SData 4).

Because the barrier phenotype manifests in the endosperm, we investigated whether these 151 hybrid response genes were endosperm-enriched or expressed in all seed tissues. By utilizing publicly available data on gene enrichment in different seed tissues (Belmonte et al. 2013; Martin et al. 2026), we found that 32 out of 151 hybrid response genes were at least 8-fold enriched in the endosperm compared to other seed tissues: one gene unique to *A.t* x *A.a*, 17 genes unique to *A.t* x *A.l,* and 14 common genes with opposite regulation (Figure 2). Notably, among these 32 genes, all genes differentially expressed in *A.t* x *A.a* were upregulated compared to both parents, while genes differentially expressed in *A.t* x *A.l* were downregulated. Three of the genes belong to the MADS-box gamma type-I TFs, a protein family postulated to play a role in the developmental timing of endosperm cellularization, as well as the establishment of hybrid barriers (Walia et al. 2009; Bemer et al. 2010; Zhang et al. 2018; Bjerkan et al. 2020). One of these is *AGL62*, shown to yield seeds with precocious cellularization upon mutation (Kang et al. 2008). Our results concur with previously published findings, as *AGL62* is shown here to be upregulated in a hybrid with a late endosperm cellularization phenotype, and downregulated in a hybrid with an early endosperm cellularization phenotype. In addition, also other genes known to regulate endosperm cellularization or seed size were identified as endosperm-specific hybrid response genes including *WRKY DNA-BINDING PROTEIN 10* (*WRKY10*), also known as *MINISEED3* (Luo et al. 2005), and *BETA-XYLOSIDASE 3* (*BXL3*) (Minic et al. 2006).

**Figure 2:**
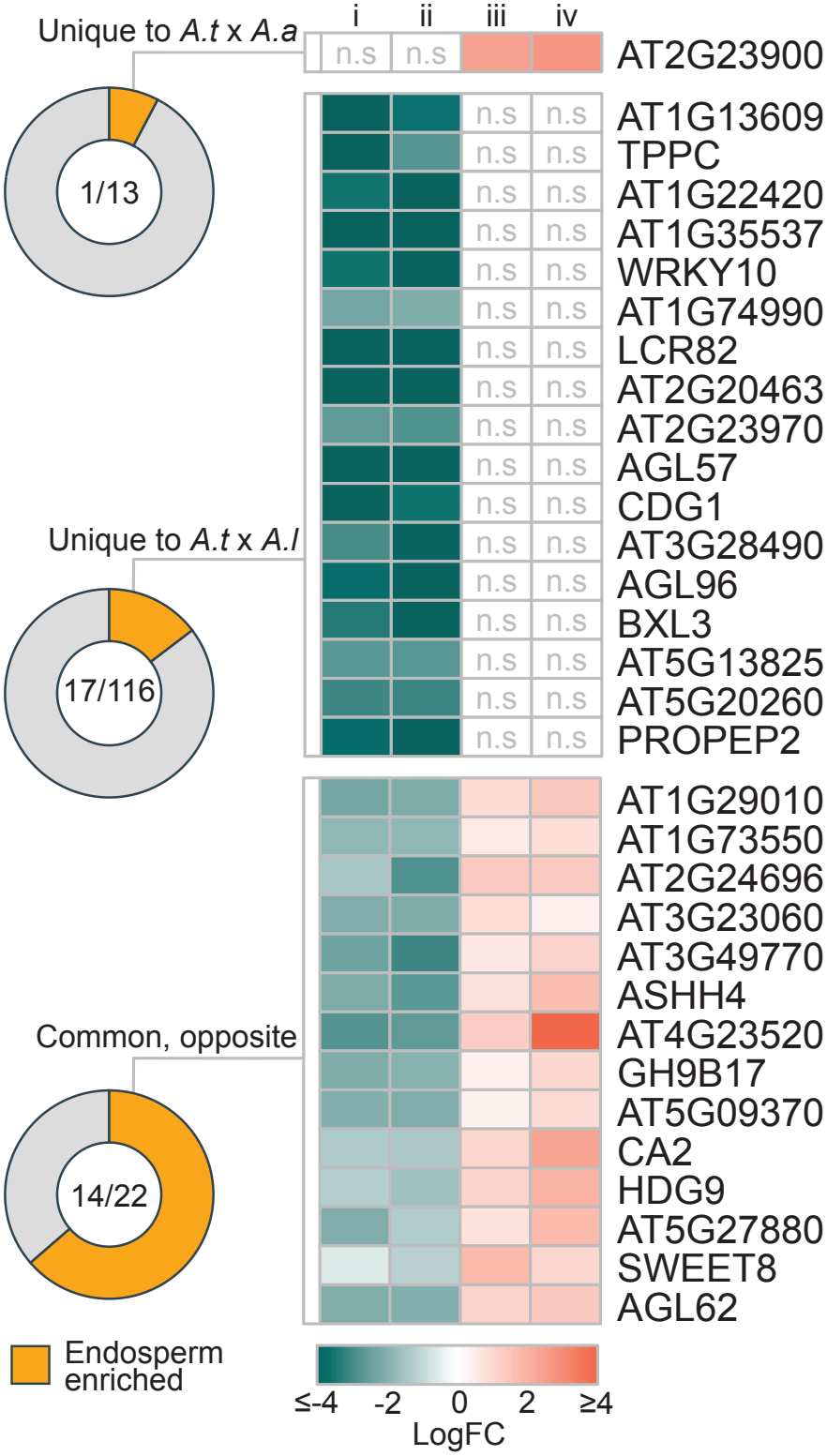
Endosperm-specific hybrid response genes. Of the 151 hybrid response genes regulated in a way that could explain the antagonistic phenotypes displayed in *Arabidopsis* hybrid endosperm, a total of 32 genes are at least 8-fold enriched in the endosperm (Belmonte et al. 2013; Martin et al. 2025). All four comparisons between the hybrids and their respective parents are shown in the heatmap, where downregulation in the hybrid compared to parents is shown in green, and upregulation in orange: i: *A.t* x *A.l* vs *A.t*, ii: *A.t* x *A.l* vs *A.l*, iii: *A.t* x *A.a* vs *A.t*, iv: *A.t* x *A.a* vs *A.a*. One gene is differentially expressed uniquely in the *A.t* x *A.a* hybrid, 17 are unique to *A.t* x *A.l* and 14 are regulated in opposite directions.

### Transmission of an *AGL35* mutant allele is perturbed in *A. thaliana* x *A. arenosa* hybrid seeds

Several studies have pointed to MADS-box Type I TFs as likely candidates for regulating endosperm-based hybrid barriers, but only *AGL62* and *PHE1* has been shown to be able to partially rescue *A.t* x *A.a* seeds (Josefsson et al. 2006; Walia et al. 2009). We were unable to replicate the effect of *agl62* on the *A.t* x *A.a* hybrid in a previous study, however, we found that mutation of *AGL35* had a negative effect on the germination of *A.t* x *A.a* seeds, but a positive effect on the germination of *A.t* x *A.l* seeds (Bjerkan et al. 2020, 2023). *AGL35* is differentially expressed between the two different hybrids, where its expression mimics that of *A. arenosa* in the *A.t* x *A.a* hybrid, and that of *A. thaliana* in the *A.t* x *A.l* hybrid (SData 3). In order to test whether the *agl35* mutation is causative for the opposite post-zygotic effects observed through germination assays in *A.t* x *A.a* and *A.t* x *A.l* F1 hybrids (Bjerkan et al. 2023), we used a heterozygous *agl35-1* mutant in *A. thaliana* as the mother in the two hybrid crosses. The seeds were allowed to dry before germination on MS-2 plates, where they were genotyped for the *agl35-1* allele. If the mutation has no effect on the hybrid barrier, the expectation would be that 50 % of the offspring had inherited the mutant allele. However, we found a highly significant reduction in the *agl35-1* allele frequency in the F1 seedlings from the *A.t* x *A.a* cross (SFigure 6A), concurrent with previous findings (Bjerkan et al. 2023). In contrast with the previous reports, no significant change in transmission frequency of the mutant allele was observed in the F1 offspring of *A.t* x *A.l*. To address whether the *agl35-1* mutation has any effect on hybrid post germination viability, the seedlings were categorized into three distinct phenotypic classes: green and healthy, small and necrotic, or an intermediate phenotype displaying color and size variation. The offspring of neither hybrid cross showed any difference in scored fitness between the mutant and non-mutant groups in four-weeks-old seedlings (SFigure 6B).

### Misregulated imprinted genes in hybrid seeds reflect conserved parental expression

Deregulation of known imprinted genes can affect the hybrid barrier in *Arabidopsis* (Walia et al. 2009; Burkart-Waco et al. 2012; Wolff et al. 2015). Therefore, we proceeded to investigate whether there are previously reported imprinted genes among the hybrid response genes. Out of 32 endosperm-specific hybrid response genes, six are published imprinted genes in at least one of the parental species: *AT3G23060*, *AGL96,* and *HDG9* are MEGs, while *AT2G24696*, *AT3G49770,* and *CDG1* are PEGs (Gehring et al. 2011; Hsieh et al. 2011; Pignatta et al. 2014; Wolff et al. 2015; Klosinska et al. 2016; Hornslien et al. 2019, 2025; Picard et al. 2021; van Ekelenburg et al. 2023). To explore whether these genes retain their parental bias also in a hybrid context, we analysed parent-of-origin effects in *A.t* x *A.a* and *A.t* x *A.l*. All genes with a one-to-one ortholog between the parental species were analysed if homozygous control samples mapped to the correct species reference genome at least 5-fold (SData 5). Homozygous samples were also used to set thresholds for low expression (SFigure 7A). First, genes showing equal or only small differences between the maternal and paternal alleles were considered biallelically expressed genes (BEGs) or weakly biased. Then, genes where one allele was expressed at least 2-fold (1 log_2_ fold) compared to the other were considered biased (SFigure 7B). In addition, only genes displaying an eight-fold enrichment in the endosperm compared to all other seed tissues were considered maternally biased (Belmonte et al. 2013; Martin et al. 2026). In addition, differential expression analysis was performed between the homozygous samples from parental species to control for differences in expression levels between species (SFigure 8, SData 6).

Among the endosperm-specific hybrid response genes previously identified as imprinted, *AGL96* did not show any parental bias in either hybrid (Table 1). The five other genes all retained their parental bias in the *A.t* x *A.a* hybrid, but three had only a weak bias in the *A.t* x *A.l* hybrid. A possible explanation for this uneven pattern might be the fact that all genes in question showed downregulation in the *A.t* x *A.l* hybrid compared to the *A.t* x *A.a* hybrid, as well as the parents, making the detection of parental biases vulnerable to individual differences between the replicates. In conclusion, there is no apparent pattern of dysregulation of allelic ratios among the imprinted hybrid response genes.

**Table 1:** Hybrid response genes known to be imprinted in parental species. Log_2_ fold change (logFC) between the alleles of *Arabidopsis* hybrids of published maternally expressed genes (MEGs) or paternally expressed genes (PEGs) in *A. thaliana* (*A.t*)*, A. arenosa* (*A.a*), or *A. lyrata* (*A.l*) among the identified hybrid response genes. LogFC is indicated for the *A.t* x *A.a* hybrid and the *A.t* x *A.l* hybrid for each gene. A positive maternal:paternal (mat:pat) logFC indicates a bias towards the maternal (*A.t*) allele, while a negative logFC indicates a bias towards the paternal (*A.a* or *A.l*) allele. Biparentally expressed genes (BEGs) indicate no parental bias. A non-significant bias (adjusted p-value > 0.05) is indicated with n.s. Low expression (< 100 total reads or < 20 reads per replicate) is marked with asterisks.

|  | *A.t* x *A.a* |  | *A.t* x *A.l* |  |  |  |
| **Genename** | **Mat:pat (logFC)** | **Status** | **Mat:pat (logFC)** | **Status** | **Published imprinting** | **Reference** |
|---|---|---|---|---|---|---|
| AT3G23060 | 1.94 | Maternally biased | 0.69 | Weak maternal | MEG (*A.t*, *A.a*) | (Wolff et al. 2015; Hornslien et al. 2019, 2025; Picard et al. 2021) |
| AGL96 | 0.21 | BEG | 0.25 | BEG* | MEG (*A.t*) | (Wolff et al. 2015; Hornslien et al. 2019) |
| HDG9 | 3.58 | Maternally biased | 1.29 | Weak maternal (n.s) | MEG (*A.t*) | (Gehring et al. 2011; Hsieh et al. 2011; Pignatta et al. 2014) |
| AT2G24696 | -1.12 | Paternally biased | -0.86 | Weak paternal (n.s) | PEG (*A.t*, *A.a*) | (Klosinska et al. 2016; Hornslien et al. 2025) |
| AT3G49770 | -3.31 | Paternally biased | -2.81 | Paternally biased* | PEG (*A.t*, *A.a*) | (Pignatta et al. 2014; Wolff et al. 2015; Hornslien et al. 2019, 2025; van Ekelenburg et al. 2023) |
| CDG1 | -4.19 | Paternally biased | -1.43 | Paternally biased* | PEG (*A.a*) | (Hornslien et al. 2025) |

As identified hybrid response genes did not seem to have a pattern of allelic dysregulation, we next analysed all previously identified imprinted genes, regardless of whether they showed differential expression compared to their parents. Of 1,660 published imprinted genes (SData 7) (Kinoshita et al. 1999; Gehring et al. 2011; Hsieh et al. 2011; Wolff et al. 2011; Pignatta et al. 2014; Klosinska et al. 2016; Hornslien et al. 2019; Picard et al. 2021), 179 and 126 endosperm-specific genes could be analysed for the *A.t* x *A.a* and *A.t* x *A.l* hybrid, respectively. More than half of these genes were biparentally expressed in the hybrids, or had only a weak parental bias, while approximately 10 % showed the opposite parental bias than what was published (Figure 3A). To further investigate this observation, differences in expression levels between the parental species were compared to the difference in expression between the two alleles of the hybrid (Figure 3B and 3C). For most genes that did not retain their imprinted expression pattern, the allelic expression difference correlated with the differential expression between the parents, as indicated in Figure 3B and 3C along the diagonal lines. For instance, the well-established MEG *MEDEA* (Kinoshita et al. 1999) displayed a paternal bias in the *A.t* x *A.a* hybrid that can be explained by different gene expression between the parental species. *ALPHA-FUCOSIDASE 1* (*FXG1*) has previously been shown to change its imprinting status in *A.t* x *A.a* hybrids (Burkart-Waco et al. 2015). Here, we show that the observed *FXG1* hybrid parental bias is correlated with the differential expression found between the parents. Among the exceptions to this pattern was *SKU5-SIMILAR 13* (*SKS13*), which was not significantly differentially expressed between any of the parents, but was found to have a clear paternal bias in both hybrids, even though it is reported to be a MEG in *A. thaliana* (Gehring et al. 2011). Taken together, our findings suggest that conservation of parental expression patterns explain most of the dysregulated imprinted genes in *Arabidopsis* hybrids.

**Figure 3:**
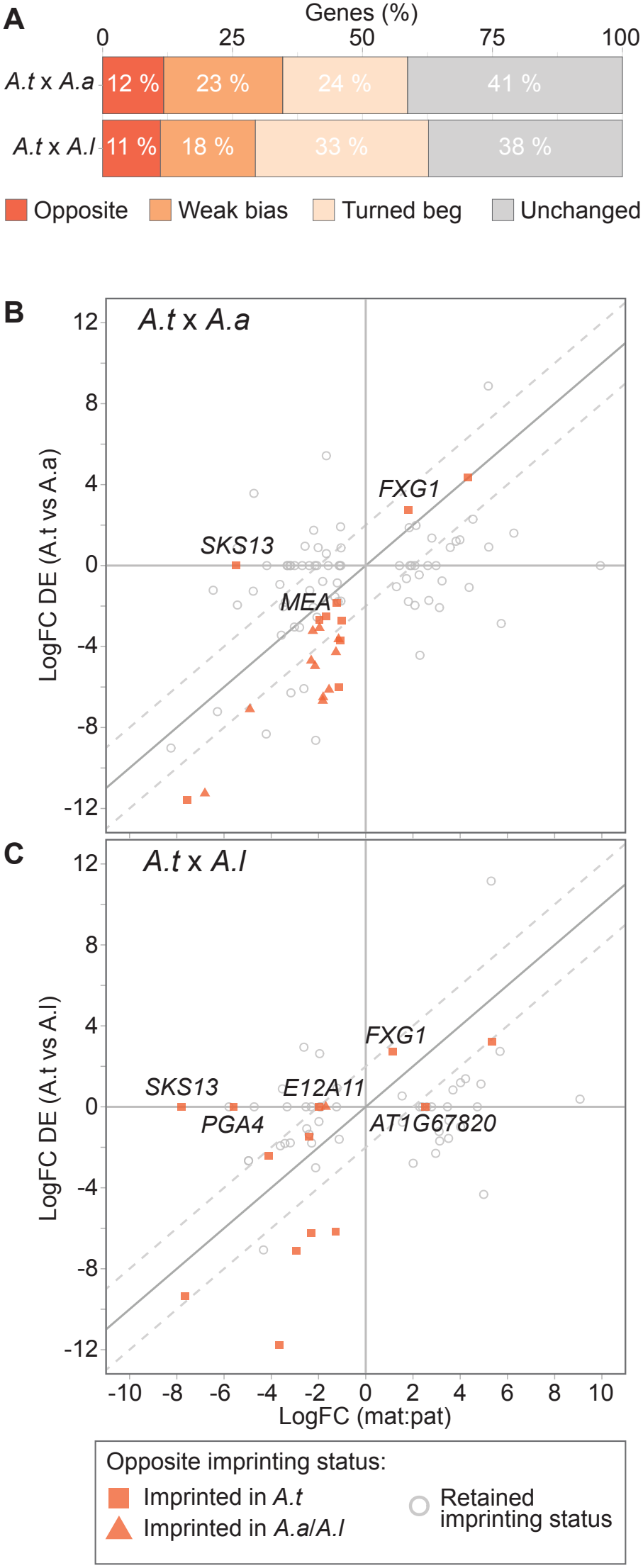
Imprinted genes show changed allelic bias in hybrids, mostly due to expression differences between the parents. Parental bias of published imprinted genes was analysed in *A. thaliana* x *A. arenosa* (*A.t* x *A.a*) and *A. thaliana* x *A. lyrata* (*A.t* x *A.l*) hybrid seeds. **A** Among genes imprinted in either parental species that also could be analysed in hybrid seeds, about 40 % retain a clear parental bias also in hybrids (at least a two-fold difference between the expression of the maternal and paternal allele). About 50 % show only a weak bias (less than 2-fold difference between alleles) or are biallelically expressed (BEGs), while 12 % and 11 % of imprinted genes show the opposite expression bias compared to what is previously identified in the parental species (a published MEG show paternal bias in the hybrid, or vice versa). Note that maternally biased genes not enriched in the endosperm are removed from this analysis, as well as PEGs shifting to weak bias or BEG, due to underestimation of the paternal allele in a whole seed context. n=179 and 126 genes for the *A.t* x *A.a* and *A.t* x *A.l* hybrids, respectively. **B** and **C** Log_2_ fold differences between the maternal and the paternal allele for biased genes in the hybrid (logFC mat:pat) are plotted against the log_2_ fold differential gene expression (logFC DE) between the parental species for *A.t* x *A.a* (B) and *A.t* x *A.l* (C), among published imprinted genes. The diagonal solid line indicates equal log_2_ fold values between the alleles in the hybrid and the gene expression between the parents, dashed lines indicate a log_2_ fold difference of one in both directions. Most biased genes show a retained allelic preference in the hybrid compared to published imprinting status (grey open circles). Genes with a different allelic bias published for the parental species are marked orange (squares for imprinted genes in *A.t*, triangles for *A.a* or *A.l*), where the majority of changed parental bias patterns correlate with differential expression of the gene between the parental species. Non-significant differential expression between parental species is plotted as 0 on the y-axis. Only genes with a parental bias in each hybrid (at least a 2-fold difference between the expression of the two alleles) are plotted.

Next we analysed allele specific gene regulation of genes with a changed parental bias in the hybrids, but no differential expression between the parental species, by analysing the number of reads from hybrid samples that mapped to the two parental genomes. By normalizing mapped reads across all samples, we were able to show that the maternal alleles of reported MEGs *SKS13* and *PGA4* are silenced in both hybrids. Both genes are expressed as MEGs in *A. thaliana*, but in the hybrid, expression is almost exclusively originating from the paternal allele (SFigure 9A). In addition, both *E12A11* and *AT2G05330* follow general trends of higher expression of both alleles the *A.t* x *A.l* hybrid compared to the parental *A. thaliana* and *A. lyrata* controls, with a slight preference towards paternal expression. *PHE1* is one of few genes that have previously been shown to follow such a pattern in hybrids and to affect the hybrid barrier in *A.t* x *A.a* (Josefsson et al. 2006; Burkart-Waco et al. 2015). Since *PHE1* has two and six orthologs in *A. arenosa* and *A. lyrata*, respectively (Bramsiepe et al. 2023), we analysed *PHE1* by merging all reads from orthologous genes within each species. By this approach, we were able to replicate the results of Burkart-Waco et al. (2015) for *PHE1*, as well as for *AT1G067820* and *FXG1*, all showing activation of the maternal allele in the hybrid (SFigure 9B). The ability of each ortholog to map to its correct genome was verified for all genes mentioned (SFigure 9C).

### Parentally biased genes in both hybrids are biased towards the same parental allele

To expand our analysis of allelic biases in *Arabidopsis* hybrids, and how parental bias in general correlates to conserved parental expression, we included all identified parentally biased genes in the *A.t* x *A.a* and *A.t* x *A.l* hybrids, 868 and 667 respectively (SFigure 7B). When comparing all significant log_2_ fold parental biases (mat:pat) in each hybrid to each gene’s log_2_ fold change in expression between the hybrids’ respective parents, the majority of genes (63 and 60 %) showed a parental bias correlating to the differential expression between the parental species (Figure 4A). This confirms our previous finding that the majority of parental bias in hybrids reflects conserved parental expression levels. However, 24% and 23% of biased genes in *A.t x A.a* and *A.t* x *A.l* are biased despite no significant differential expression between parents, and 13% and 18% show a bias towards the parent with the lowest expression level (Figure 4A). Possible explanations for parental bias towards the parent with the lowest expression include “true” parental effects, i.e. not conserved parental expression, but parental allele specific gene regulation. When comparing genes with a parental bias in both hybrids, all but one gene (*AT5G14470* - a GHMP kinase family protein) have the same parental bias in both hybrids (Figure 4B). Among the genes with the strongest maternal bias is *HOMEDOMAIN GLABROUS 2* (*HDG2*), for which several other genes of the same protein family are known to be imprinted (Kinoshita et al. 2004; Nakamura et al. 2006; Pignatta et al. 2018). Genes with strong paternal bias in both hybrids include *SKS13* and *FASCICLIN-LIKE ARABINOGALACTAN PROTEIN 3 PRECURSOR* (*FLA3*), both involved in male gametophyte development (Li et al. 2010; Zhang et al. 2022), despite the fact that *SKS13* is a reported MEG in *A. thaliana* (Gehring et al. 2011).

**Figure 4:**
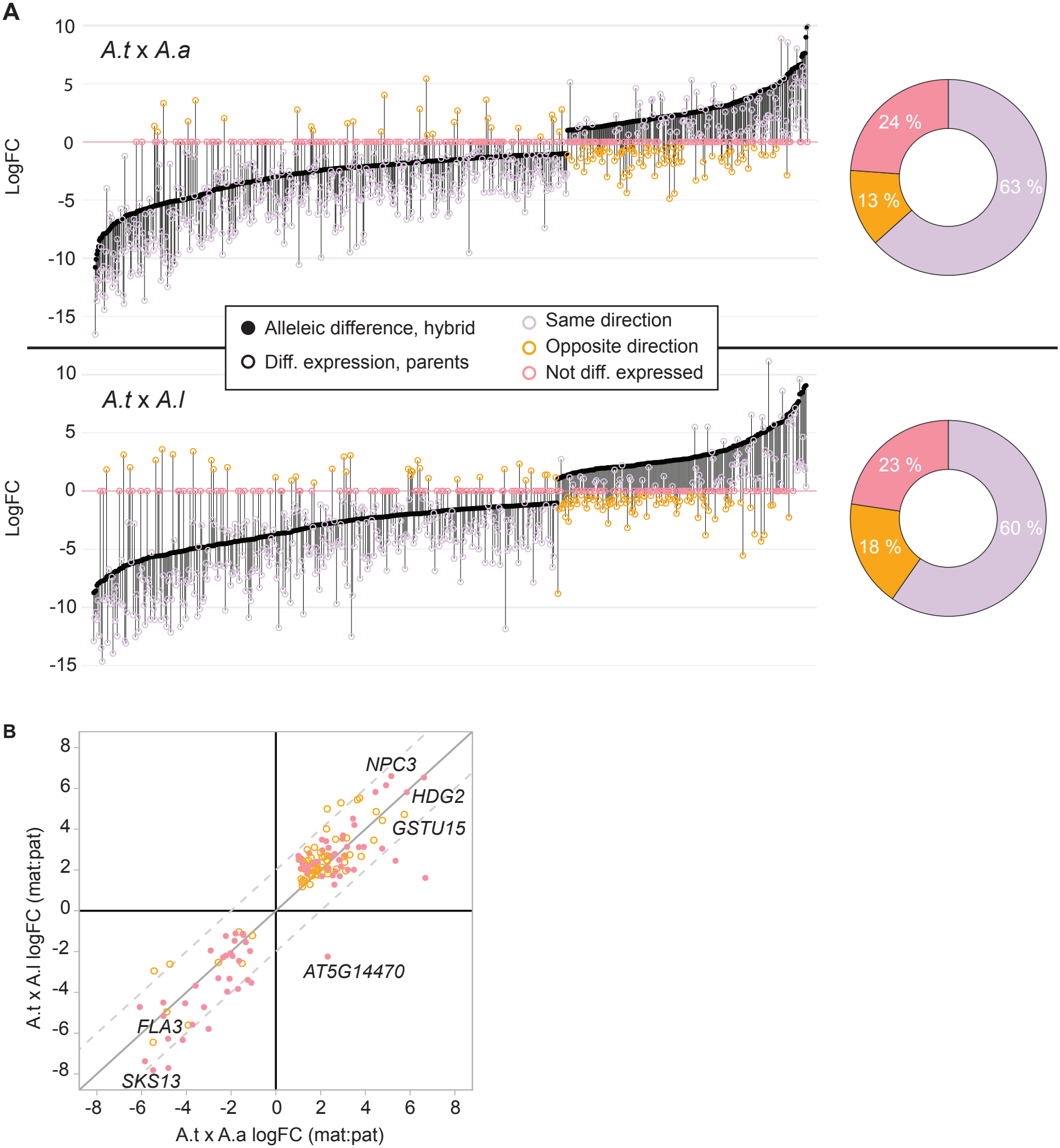
Parentally biased genes follow the same trends in *Arabidopsis* hybrids. **A** For the *A. thaliana* x *A. arenosa* (*A.t* x *A.a*; top) and the *A. thaliana* x *A. lyrata* (*A.t x A.l*; bottom) hybrids, parentally biased genes are sorted from the lowest maternal:paternal (mat:pat) log_2_ fold change (logFC) value (differential expression between alleles within each hybrid; black curve) and plotted together with the log_2_ fold change value of the differential expression of the gene between the two parental species (open circle). Each open circle is connected to its corresponding mat:pat value by a vertical, black line. For 63 and 60 % of biased genes in each hybrid, respectively, the parental bias in the hybrids correlates to the differential expression of the same gene between the parental species (lilac open circles). However for the remaining ∼ 40 %, the biased allelic expression in the hybrids could not be explained by differential expression between the parents as it was either not significant (pink open circles; plotted as logFC = 0 for differential expression) or biased towards the parent with the lower expression (yellow open circles). **B** Mat:pat log_2_ fold changes for parentally biased genes in both hybrids in the pink and yellow group from A were plotted against each other. All but one gene have the same parental allelic bias in both hybrids (top right square for maternally biased or bottom left square for paternally biased). Solid grey line represents equal mat:pat logFC values in both hybrids, dashed grey lines indicate a difference of two between the log_2_ fold change values on the x- and y-axis.

### Higher temperature delays endosperm cellularization in *A. thaliana* x *A. lyrata* seeds

Temperature has been described as a factor that can affect hybrid survival, as raising the temperature from 18 to 26 °C immediately after fertilization has been shown to alleviate the hybrid barrier in the *A.t* x *A.l* hybrid, but aggravate the barrier in *A.t* x *A.a* (Bjerkan et al. 2023). We propose that elevated temperature delays endosperm cellularization in hybrids, thus explaining why temperature has the opposite effect on the two different *Arabidopsis* hybrids described here. To address this hypothesis, we analysed endosperm development at the embryo globular stage at 18 and 26 °C from *A.t* x *A.l* crosses. The *A.t* x *A.l* hybrid was chosen since it already at this stage initiates precocious endosperm cellularization. Indeed, we observed a significantly lower rate of precocious cellularization in hybrid seeds developed at 26 °C, as complete or partially complete cellularization was observed in more than 80 % of the seeds at 18 °C, but only in about 25 % at 26 °C. Cellularization was not initiated at all in any of the homozygous controls, at any of the temperatures (Figure 5). This finding supports our above hypothesis and demonstrates that the hybrid barrier alleviated by elevated temperature in the *A.t* x *A.l* hybrid is directly coupled to regulation of endosperm cellularization by temperature cues.

**Figure 5:**
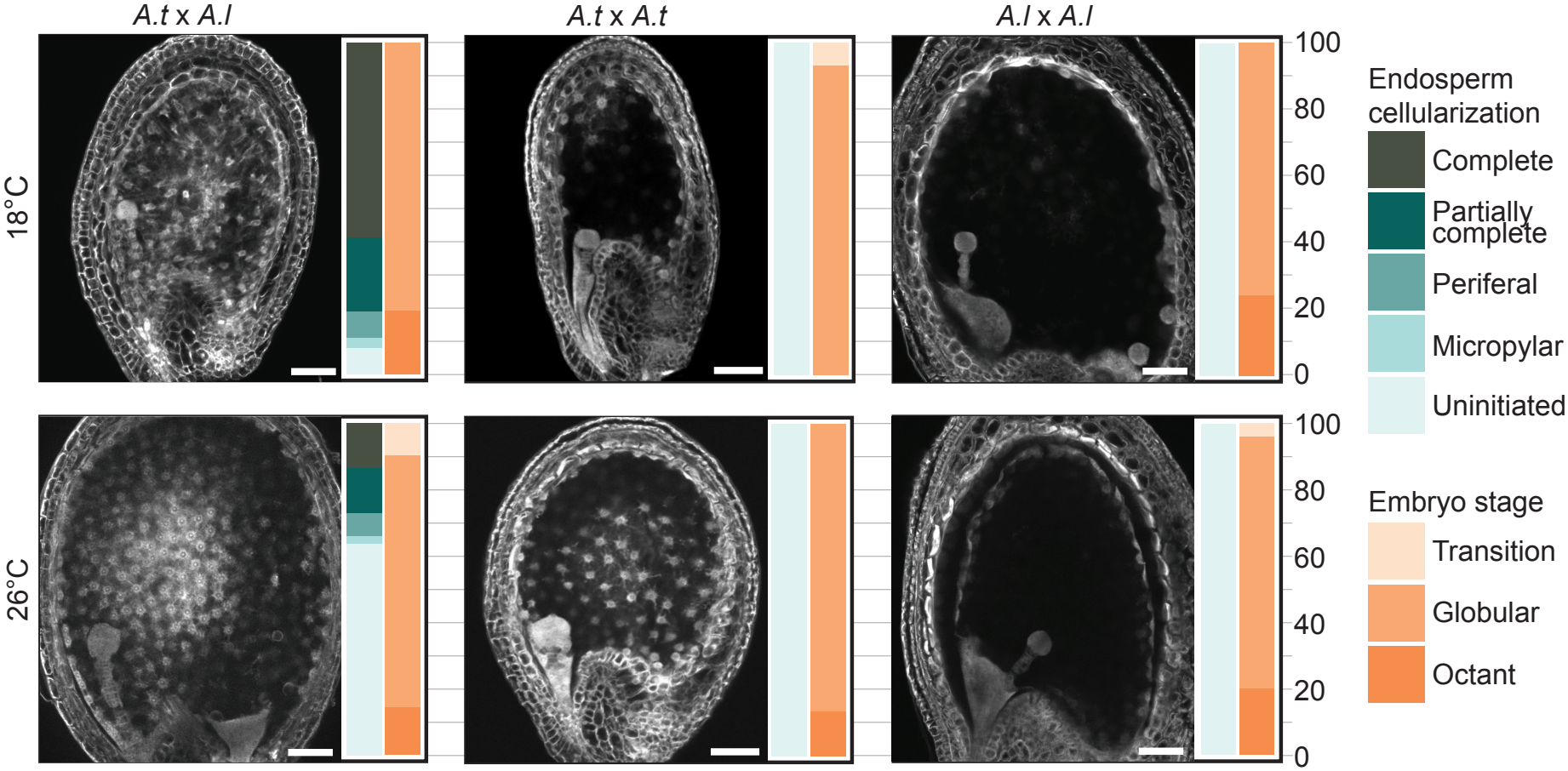
Elevated temperature during seed development alleviates the hybrid barrier phenotype in *A. thaliana* x *A. lyrata* hybrids. Confocal images of feulgen-stained *A. thaliana* x *A. lyrata* (*A.t* x *A.l*) hybrid seeds at 18 °C show that most seeds are in the globular embryo developmental stage, and 80 % of the seeds have already completed or partially completed endosperm cellularization. When raising the temperature from 18 to 26 °C, a significant shift in timing of endosperm cellularization can be observed at the same embryo developmental stage, as only 25 % of the seeds displayed complete or partially complete cellularization at the higher temperature (p-value = 3.36 ⋅ 10^7^, adjusted for multiple pairwise tests). For the *A.t* x *A.t* and *A.l* x *A.l* control crosses, no seeds had initiated endosperm cellularization, as expected for globular stage seeds. Embryo stages were not significantly different between any of the crosses. The statistical test was Chi-squared test, see SData 8 for details. Scale bar = 50 µm.

### Expression of hybrid response genes increases with temperature

To analyse the genetic basis of the observed temperature effect, we generated a new set of hybrid transcriptome data at 26 °C. Globular embryo developmental stage at this temperature was determined to be 2.5 DAP (Col-0), 5 DAP (*A.a*), and 7 DAP (*A.l*) for the homozygous control crosses, and 4 DAP for both *A.t* x *A.a* and *A.t* x *A.l* hybrids (SFigure 10; SData 2). Individual samples within different crosses clustered by cross-type in the PCA including samples developed at both 18 and 26 °C (SFigure 11).

A differential gene expression analysis was performed for all genotypes between 18 and 26 °C (SFigure 12). Comparisons involving the homozygous control samples were intended as filters for species-specific temperature effects, as the temperature-dependent shift in survival rate is hybrid-specific (Bjerkan et al. 2023). A high degree of individual variation in the outbreeders was likely the cause for fewer significant results compared to the inbreeder *A. thaliana.* Differentially expressed genes regulated at least one log_2_ fold in the homozygous control comparisons were used to filter out the genes under species-specific temperature effect, before comparing the output from both comparisons between 18 and 26 °C for the hybrids. A total of 5,931 and 4,783 genes were significantly regulated in the *A.t* x *A.a* and *A.t* x *A.l* hybrids, respectively, while 769 and 567 genes also had species-specific temperature effects. When comparing the genes with a hybrid-specific temperature effect, 2,355 were differentially expressed in both, while 2,202 (*A.t* x *A.a*) and 1,493 (*A.t* x *A.l*) were unique to each hybrid (Figure 6A; SFigure 13). Following the hypothesis that the hybrid-specific temperature effect results in delayed endosperm cellularization in both hybrids, we continued with the differentially expressed genes that were significant in both hybrids, and were regulated in the same direction. When comparing log_2_ fold changes in both hybrids, we found that most genes were upregulated at 26 °C compared to 18 °C, and 39 genes were upregulated at least 4-fold in both hybrids (Figure 6B; SFigure 14A). In the class of genes that were expressed higher at 18 °C compared to 26 °C, only one gene was regulated more than 4-fold in both hybrids, *PIN-FORMED8* (*PIN8*). The presence of hybrid response genes among genes with a hybrid temperature effect was also investigated (marked with yellow triangles in Fig. 6B). Out of the 32 endosperm-specific hybrid response genes (Figure 2), 23 had a temperature effect, and 22 were upregulated in both hybrids at 26 °C (SFigure 14B). Among them were *AGL62* and *WRKY10*, both linked to delayed endosperm cellularization when upregulated (Luo et al. 2005; Kang et al. 2008). All hybrid response genes upregulated at the higher temperature tended to be under stronger regulation in the *A.t* x *A.l* hybrid, in concordance with the previous report that the temperature effect on germination is more obvious in this hybrid (Bjerkan et al. 2023). Of the hybrid response genes showing hybrid-specific temperature response, *AGL96* was the only one that was not upregulated at 26 °C in both hybrids. It was slightly downregulated at 26 °C compared to 18 °C in the *A.t* x *A.a* hybrid, but upregulated in *A.t* x *A.l* (SFigure 14B).

**Figure 6:**
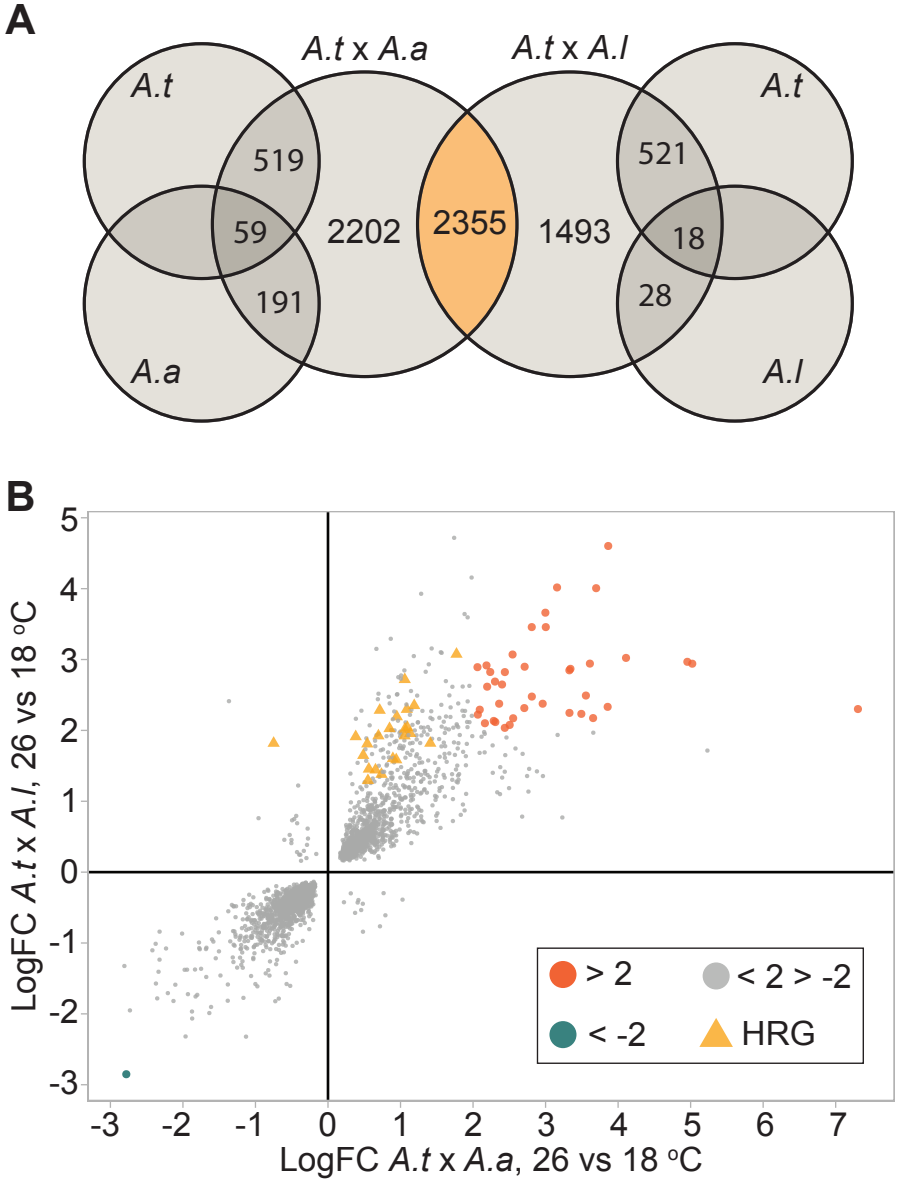
Temperature effects on gene expression in *Arabidopsis* hybrids. **A** Differential gene expression (DEG) analysis between selfed control crosses and hybrid seeds developed at 26 °C compared to 18 °C for *A. thaliana* x *A. arenosa* (*A.t* x *A.a*) and *A. thaliana* x *A. lyrata* (*A.t* x *A.l*). Each circle represents a DEG analysis between the two temperatures. A total of 5,326 and 4,415, differentially expressed genes with a single ortholog in all species were identified for *A.t* x *A.a* and *A.t* x *A.l* respectively. After filtering away genes with a 2-fold temperature effect in homozygous crosses, 2,355 genes are in the intersection between the two hybrids. **B** Scatter plot showing log_2_ fold changes (logFC) of significant differentially expressed genes in each hybrid. Genes with higher expression at 26 °C in both hybrids fall into the top right rectangle, while genes with higher expression at 18 °C in both hybrids fall into the bottom left square. Any genes with opposite regulation patterns are placed in the top left or bottom right rectangles. Genes commonly regulated at least 4-fold are colored orange (higher at 26 °C) and teal (higher at 18 °C). Of 32 endosperm specific hybrid response genes (HRG), marked with yellow triangles, 23 were significantly regulated in both hybrids between the two temperatures.

We further conducted the hybrid response analysis as described for 18 °C, on the same crosses but on samples from seeds developed at 26 °C (SFigure 15). We identified a total of 110 hybrid response genes at this temperature, 21 and 84 unique to *A.t* x *A.a* and *A.t* x *A.l*, respectively, and five genes displaying opposite regulation direction between the two hybrids (SData 10). In the overlap between hybrid response genes at 18 °C (151 genes) and 26 °C (110 genes), we identified 37 genes (SFigure 15F). Only two of them were endosperm-specific: *WRKY10* (unique to *A.t* x *A.l* at 18 °C and oppositely regulated at 26 °C) and *AT2G20463*, encoding a defensin-like family protein (unique to *A.t* x *A.l* at both temperatures).

### Temperature change exerts allele-specific effects on gene expression in hybrid seeds

In order to investigate whether temperature affects parental bias in *Arabidopsis* hybrids, we analysed parental allele specific expression of the hybrid samples from 26 °C (as described for 18 °C). We identified 991 and 726 parentally biased genes in the *A.t* x *A.a* and *A.t* x *A.l* hybrids, respectively (SFigure 16A). We compared the genes with a parental bias at both temperatures for each hybrid, and found that all genes with at least a 2-fold difference between maternal and paternal expression at both temperatures retained their directional bias (SFigure 16B and C). Even though raising the temperature did not make a maternally biased gene paternally biased or vice versa, some genes had a stronger bias at one of the temperatures, suggesting that elevated temperature affects the two alleles differently. To further elucidate this, we compared the absolute change in fold difference between the two alleles, at the two temperatures, with the temperature effect measured for the gene. For this analysis, we allowed each gene to have a below-threshold expression level at one of the temperatures, but not both. Based on the difference in parental bias combined with how the gene as a whole was regulated in regard to temperature, we determined which allele was subjected to the strongest temperature regulation. We could not identify an obvious link between overall temperature effect and allele-specific regulation (Figure 7). The maternal and paternal allele was equally affected by temperature for most genes. Intriguingly, however, some genes showed a higher difference in parental bias compared to the overall temperature effect, such as *NPC2*, indicating that temperature may have an antagonistic effect on the expression of the two orthologs within the hybrid. In addition, the temperature effect on genes such as *FXG1* was estimated to be stronger on the paternal ortholog in *A.t* x *A.a*, but had a more equal effect on the two orthologs in *A.t* x *A.l*. Among the genes with a strong maternal regulation between the two temperatures in the *A.t* x *A.a* hybrid was *INDOLE-3-ACETIC ACID 29* (*IAA29*), a gene encoding a negative regulator of auxin signaling in *A. thaliana* (Takahashi et al. 2025).

**Figure 7:**
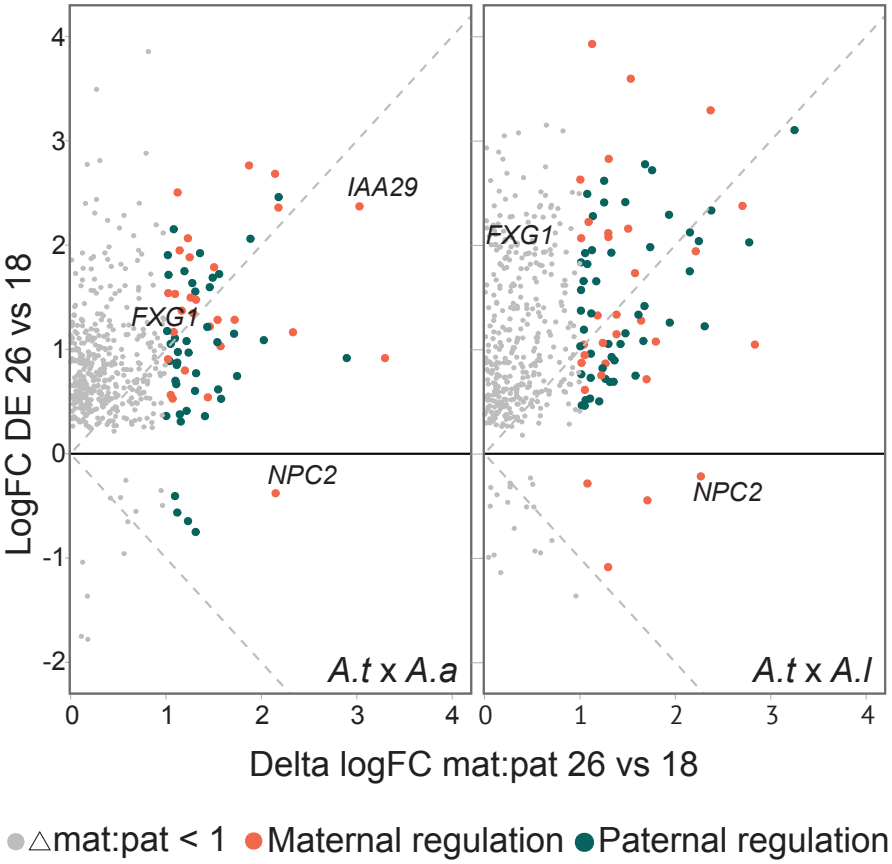
Temperature affects gene expression in an ortholog-specific manner. The absolute difference (log_2_ fold change) in maternal and paternal (mat:pat) expression between 26 and 18 °C is plotted on the x-axis, whereas differential expression (DE) of each gene (both orthologs) of 26 vs 18 °C is plotted on the y-axis. Only genes with a common temperature effect in both hybrids are plotted, *A. thaliana* x *A. arenosa* (*A.t* x *A.a*; left) and *A. thaliana* x *A. lyrata* (*A.t* x *A.l*; right). Datapoints are colored based on what ortholog is estimated to have the biggest expressional difference between 26 and 18 °C, orange for the maternal ortholog, and teal for the paternal. The dashed line indicates the same change in parental bias as the overall expression of the gene as a whole.

## Discussion

In this paper, we describe the expression of hybrid response genes in F1 hybrid seeds from *A. thaliana* mothers and *A. arenosa* and *A. lyrata* fathers. By our definition, hybrid response genes are genes expressed in a transgressive way: they are differentially expressed in the same direction in comparisons between hybrids and their respective parents, outside the parental expression range. The pattern of non-conforming expression compared to the parental expression is intriguing, and proposes the possibility of unique response patterns upon the joining of two different genomes. We here focused on the hybrid response genes with an expression pattern correlating to the opposite cellularization phenotypes observed in *A.t* x *A.a* and *A.t* x *A.l* hybrids, following two different hypotheses: either the two opposite hybrid phenotypes are caused by opposite expression of the same regulatory components, or the two phenotypes might be caused by separate mechanisms showing unique expression in one hybrid, but not the other. The narrow focus on a transgressive expression pattern led to strict criteria for identifying candidate genes. A possible outcome of this is overlooking genes that do not strictly follow these expression patterns, but still might have roles in controlling the endosperm-specific post-zygotic hybrid barrier. Hybrid response genes might themselves be controlled by, or belong to a pathway together with genes that are also associated with barrier maintenance. For example, loss of maternal *HAIKU1* (*IKU1*) has been demonstrated to improve survival of *A.t* x *A.a* seeds (Burkart-Waco et al. 2013), however, in our data, *IKU1* is only slightly deregulated in this hybrid and not differentially expressed between the two hybrids (SData 3). *AGL35* is another example, which we here show can amplify the hybrid barrier in *A.t* x *A.a* seeds upon mutation, even though it was not identified as a hybrid response gene.

Our methodology identified genes known to regulate endosperm cellularization, such as *AGL62* and *WRKY10*, both described with early cellularization phenotypes upon mutation in *A. thaliana* seeds (Luo et al. 2005; Kang et al. 2008). *BXL3* is another hybrid response gene with a possible role in seed development, where *bxl3* mutants have been shown to yield smaller seeds (Minic et al. 2006), a phenotype often attributed to precocious endosperm cellularization. Intriguingly, all three genes are lower expressed in the *A.t* x *A.l* hybrid, that display an early cellularization phenotype. Furthermore, all the endosperm-enriched hybrid response genes follow a pattern where their expression is higher in *A.t* x *A.a* compared to their parents, but lower in *A.t* x *A.l* compared to their parents, corresponding to similar mechanisms of regulation of endosperm cellularization as is described for *AGL62* and *WRKY10*, and perhaps even *BXL3* (Luo et al. 2005; Minic et al. 2006; Kang et al. 2008). The expression patterns of hybrid response genes suggest that genes regulating endosperm cellularization in connection with the endosperm-based hybrid barrier have repressing effects on cellularization rather than activating. However, further investigations are needed to fully understand whether this pattern is significant in the context of the barrier.

The effect of temperature on the endosperm-based hybrid barrier has long been an unexplored facet of the field. Still, there is evidence of temperature effects on endosperm development: in rice (*Oryza sativa*), moderate to high heat stress resulted in accelerated endosperm development, and MADS-box TFs have been shown to be regulated in a temperature-dependent manner (Folsom et al. 2014; Chen et al. 2016). The endosperm of *A. thaliana* has also been shown to be crucial for temperature sensing during the embryo-to-seedling transition (Piskurewicz et al. 2023). We have previously reported an antagonistic temperature effect on the germination rate of *A.t* x *A.a* and *A.t* x *A.l* seeds (Bjerkan et al. 2020, 2023), and here, we report that elevated temperature during seed development results in delayed endosperm cellularization in *A.t* x *A.l* seeds (Figure 5), providing context to our previous findings. We therefore hypothesize that in *Arabidopsis* hybrids, higher temperature slows down endosperm development and leads to later cellularization. This hypothesis also anticipates why the germination rate of *A.t* x *A.a* seeds is further lowered by higher temperature, as heat will likely exaggerate the late cellularization phenotype. This hypothesis is further supported by the fact that most differentially expressed genes between 26 and 18 °C in *A.t* x *A.a* and *A.t* x *A.l* are regulated in the same direction, where most show higher expression at the higher temperature (Figure 6B). Furthermore, the absolute majority of hybrid response genes show higher expression at 26 °C, aligning with an expression pattern for genes such as *AGL62* and *WRKY10* that could delay cellularization.

In our analysis, the only gene expressed at least 4-fold higher in both hybrids at 18 °C compared to 26 °C was *PIN8* (Figure 6B), an efflux carrier for auxin, a well-known plant hormone with a role in a large variety of processes throughout the plant life cycle (Woodward and Bartel 2005). Auxin has been linked to the timing of endosperm cellularization, as auxin overproduction in the endosperm can prevent endosperm cellularization, whereas depletion of auxin production can rescue paternal excess seeds (Batista et al. 2019). Interestingly, several lines of evidence link auxin transport and biosynthesis to *AGL62*: for example, *AGL62* is required for auxin transport between the endosperm and the integuments, and a supply of synthetic auxin can partially restore the precocious cellularization phenotype of *agl62* seeds (Figueiredo et al. 2016; Guo et al. 2022). In addition to our finding of opposite expression of *AGL62* in two different *Arabidopsis* hybrids, auxin biosynthesis genes *TAR1* and *YUC11* are among the non-endosperm specific hybrid response genes (SFigure 5) (Zhao et al. 2001; Luo and Di 2023). Still, mutation of *AGL62* has shown various success in attempting to rescue the *A.t* x *A.a* hybrid, which indicates that a more complex molecular network is maintaining this barrier (Walia et al. 2009; Bjerkan et al. 2020). The antagonistic nature of the expression of both *AGL62* and *TAR1* and their link to auxin biosynthesis and transport could favor the hypothesis that the same genetic components are behind the two different *Arabidopsis* hybrid phenotypes. In addition, *TAR1* also follows the same pattern as *AGL62* and *WRKY10* when subjected to elevated temperatures post-fertilization (SData 9).

In addition to auxin, abscisic acid (ABA) has been suggested to be involved in regulation of endosperm cellularization, and has been proposed to regulate the expression of *WRKY10* through *SHORT HYPOCOTYL UNDER BLUE1* (*SHB1*) (Zhou et al. 2009; Cheng et al. 2014; Bente and Köhler 2024). *SHB1* promotes expression of *WKRY10*, but elevated ABA levels block this effect, leading to downregulation of *WRKY10* and thus endosperm cellularization. At lower temperatures, ABA is retained in the endosperm, a mechanism suggested to be linked to higher germination rates of the *A.t* x *A.a* hybrid, possibly due to earlier endosperm cellularization (Chen et al. 2021; Bjerkan et al. 2023). This also fits the observation that in *A.t* x *A.l* hybrid seeds, elevated temperature leads to later cellularization and thereby higher germination rate (Figure 5). However, *SHB1* is not expressed in any of our hybrid samples (SData 3), and thus rules out ABA regulation through *SHB1* as a possible explanation for the observed expression pattern of *WRKY10*. Still, ABA-dependent gene regulation upon temperature change is an intriguing model for hybrid barrier maintenance, where further investigation might uncover novel genetic networks important in upkeeping hybrid barriers under ABA-regulation.

Several studies have pointed towards imprinted genes as possible key components in maintaining the endosperm-based hybrid barrier (Haig and Westoby 1991; Bushell et al. 2003; Gutierrez-Marcos et al. 2003; Josefsson et al. 2006; Burkart-Waco et al. 2015; Florez-Rueda et al. 2016). One of the first genes identified to have an effect on the barrier was *PHE1*, a PEG shown to have a small alleviating effect on the *A.t* x *A.a* hybrid barrier. Moreover, the expression of *PHE1* in this hybrid has been shown to be solely reliant on the maternal allele (Josefsson et al. 2006; Burkart-Waco et al. 2015). Here, we demonstrated that the activation of the maternal allele of *PHE1* is not exclusive to the *A.t* x *A.a* hybrid, as it also occurs in *A.t* x *A.l* hybrid seeds (SFigure 9). We also demonstrated the opposite situation, where the maternal allele of a reported MEG is inactivated, shown for *SKS13* in both hybrids. Still, we found that these cases are rare, as most imprinted genes with a changed parental bias compared to what has been previously published correlate with differential expression bias between the parental species (Figure 3 and 4A). Our results are largely consistent with conserved expression patterns being the likely explanation of changed parental bias, however, the exceptions demonstrate post-zygotic regulation of imprinted alleles, inconsistent with canonical mechanistic models for establishment of genomic imprinting in the gametes.

In this study, to limit the measured effects on gene expression to post-zygotic effects, plants were subjected to a higher temperature first after pollination. The allele-specific expression differences between 18 and 26 °C can thus only be explained by post-zygotic regulation, an observation further endorsing the notion of dynamic allele-specific regulation. The idea that imprinting can be regulated in a temperature-dependent manner could also explain a general lack of consensus between identified imprinted genes in different studies, as different experiments may have been conducted at different temperature regimes (Gehring et al. 2011; Hornslien et al. 2019; Picard et al. 2021; van Ekelenburg et al. 2023). However, imprinted gene expression and parentally biased gene expression in hybrids are not necessarily comparable to that extent, as it relies on an assumption that both orthologs are regulated the same way in their native contexts. An allele-specific regulation pattern between the two temperatures in the hybrid samples could also be attributed to the two orthologs relying on different regulatory sequences or molecular components.

In conclusion, the findings in this study identify several genes from different pathways known to regulate endosperm cellularization as hybrid response genes showing transgressive regulation in *A.t* x *A.a* and *A.t* x *A.l* seeds, thus suggesting several targets for further investigation. The expression of these genes shows antagonistic expression between the two hybrids, correlating to their reported opposite endosperm cellularization phenotypes. Among the endosperm-specific hybrid response genes, genes are upregulated in the *A.t* x *A.a* hybrid but downregulated in the *A.t* x *A.l* hybrid, favoring a suppressive role for genes controlling the barriers, but the significance of this pattern is yet to be discovered. The observed effect of temperature change on the expression of these genes, as well as the shift in endosperm cellularization, elucidates on the effect of temperature in hybrid seed survival and demonstrates an intriguing potential for further deciphering of endosperm-based hybrid barriers. Lastly, we here demonstrate a correlation between paternal bias in hybrid seeds and differential gene expression between the parental species as the likely explanation for the dysregulation of several imprinted genes. Taken together with the finding that expression of the two orthologs within each hybrid can be regulated differently when subjected to temperature change, our results demonstrate post-zygotic regulation of parental biases, which further substantiates the importance of parental control in barrier maintenance.

## Supporting information

The following supplemental materials are available.

SFigure 1: Embryo developmental staging in *A. lyrata*.

SFigure 2: Principal component analysis of *Arabidopsis* hybrid and homozygous samples.

SFigure 3: Differential expression between hybrids and their respective parents, and between different hybrids.

SFigure 4: Hybrid response analysis.

SFigure 5: Hybrid response candidate genes.

SFigure 6: *agl35-1* transmission is perturbed in *A.t* x *A.a* F1 hybrids, and has no effect on the fitness of germinating seedlings.

SFigure 7: Thresholds for gene inclusion and labelling of parental biases.

SFigure 8: Differential gene expression between homozygous crosses.

SFigure 9: Inactivation and reactivation of alleles of published imprinted genes in hybrids.

SFigure 10: Embryo development staging on seeds developed at 26 °C.

SFigure 11: Principal component analysis of hybrid and homozygous samples developed at 18 and 26 °C.

SFigure 12: Differential expression between different crosses at 18 and 26 °C.

SFigure 13: Temperature effect on gene expression unique to each hybrid.

SFigure 14: Temperature effect candidate genes.

SFigure 15: Differential expression between hybrids and their respective parents, and between different hybrids developed at 26 °C.

SFigure 16: Parental bias in seeds developed at 26 °C compared to 18 °C.

SData 1: Germination assays and read processing

SData 2: Embryo development staging

SData 3: *DESeq2* outputs, hybrid response analysis

SData 4: Hybrid Response Genes

SData 5: Mapping of homozygous samples to hybrid genomes

SData 6: *Limma* and *DESeq2* outputs from parental bias analysis

SData 7: Imprinted genes in *Arabidopsis* species

SData 8: Counting and statistical tests of Feulgen-stained seeds

SData 9: *DESeq2* outputs, temperature effect analysis

SData 10: *DESeq2* outputs, hybrid response analysis at 26 °C

SData 11: *Limma* and *DESeq2* outputs from parental bias analysis, 26 °C

## Author contributions

P.E.G. and A.K.B. designed the research; I.V.M. and R.M.A. performed the experiments; A.K.K. and K.S.H. provided technical assistance; I.V.M., R.M.A., A.K.K., A.K.B. and P.E.G. analysed and discussed the data; I.V.M. wrote the article; all authors revised and approved the article.

