## Supplementary Figures S1-S16 for "Transgressive expression and temperature effects identify genes explaining *Arabidopsis* interspecific endosperm barriers"

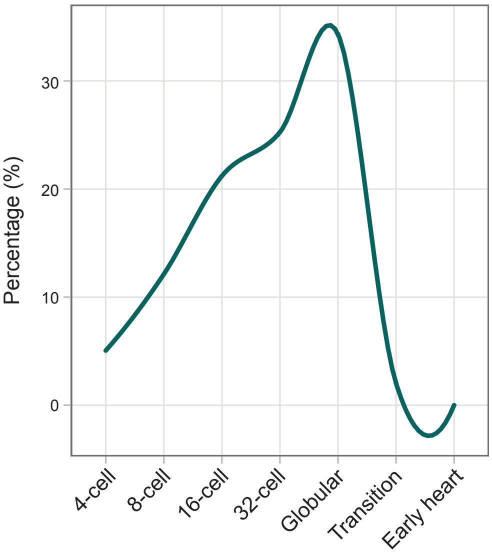


**SFigure 1 Embryo developmental staging in *A. lyrata*.** At 12 days after pollination (DAP), the majority of seeds are in the 16-cell to globular stage of embryo development. n = 99 seeds.

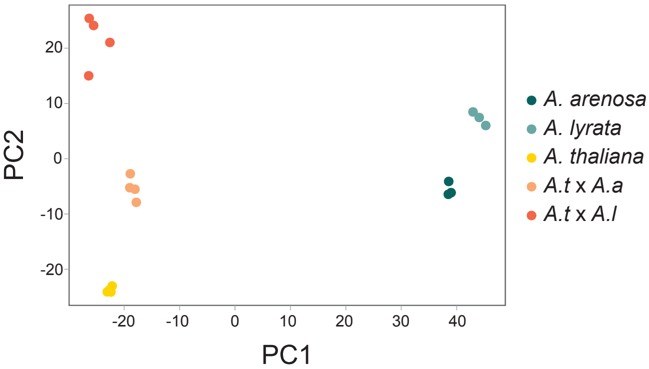


**SFigure 2 Principal component analysis of *Arabidopsis* hybrid and homozygous samples.** Principal component analysis (PCA) based on gene expression shows alignment of samples from the same cross. The first principal component (PC1) explains 59 % of the total variation, and the second principal component (PC2) explains 16 % of the total variation.

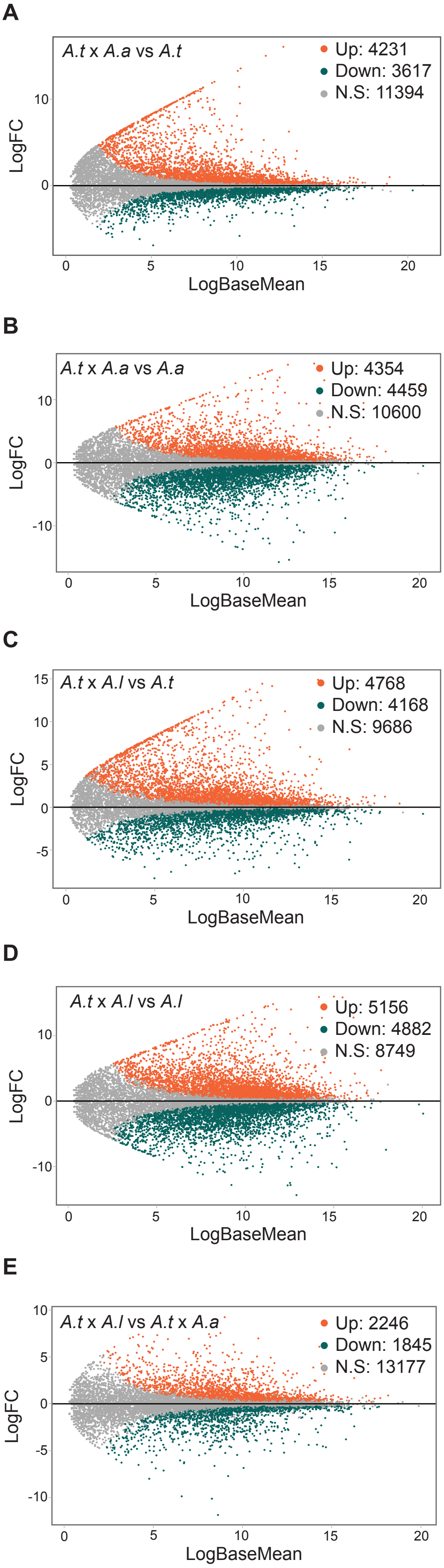


**SFigure 3 Differential expression between hybrids and their respective parents, and between different hybrids.** Differential expression is shown as log fold change (logFC) on the y-axis, while the log transformed average expression (LogBaseMean) is on the x-axis. Significantly (adjusted p-value $< 0.05$) upregulated genes are marked orange, significantly downregulated are marked in green. Genes not significantly regulated are colored grey. *A.t* = *A. thaliana*, *A.a* = *A. arenosa*, *A.l* = *A. lyrata*. Comparisons shown are *A.t* x *A.a* vs *A.t* (A), *A.t* x *A.a* vs *A.a* (B), *A.t* x *A.l* vs *A.t* (C), *A.t* x *A.l* vs *A.l* (D) and *A.t* x *A.l* vs *A.t* x *A.a* (E).

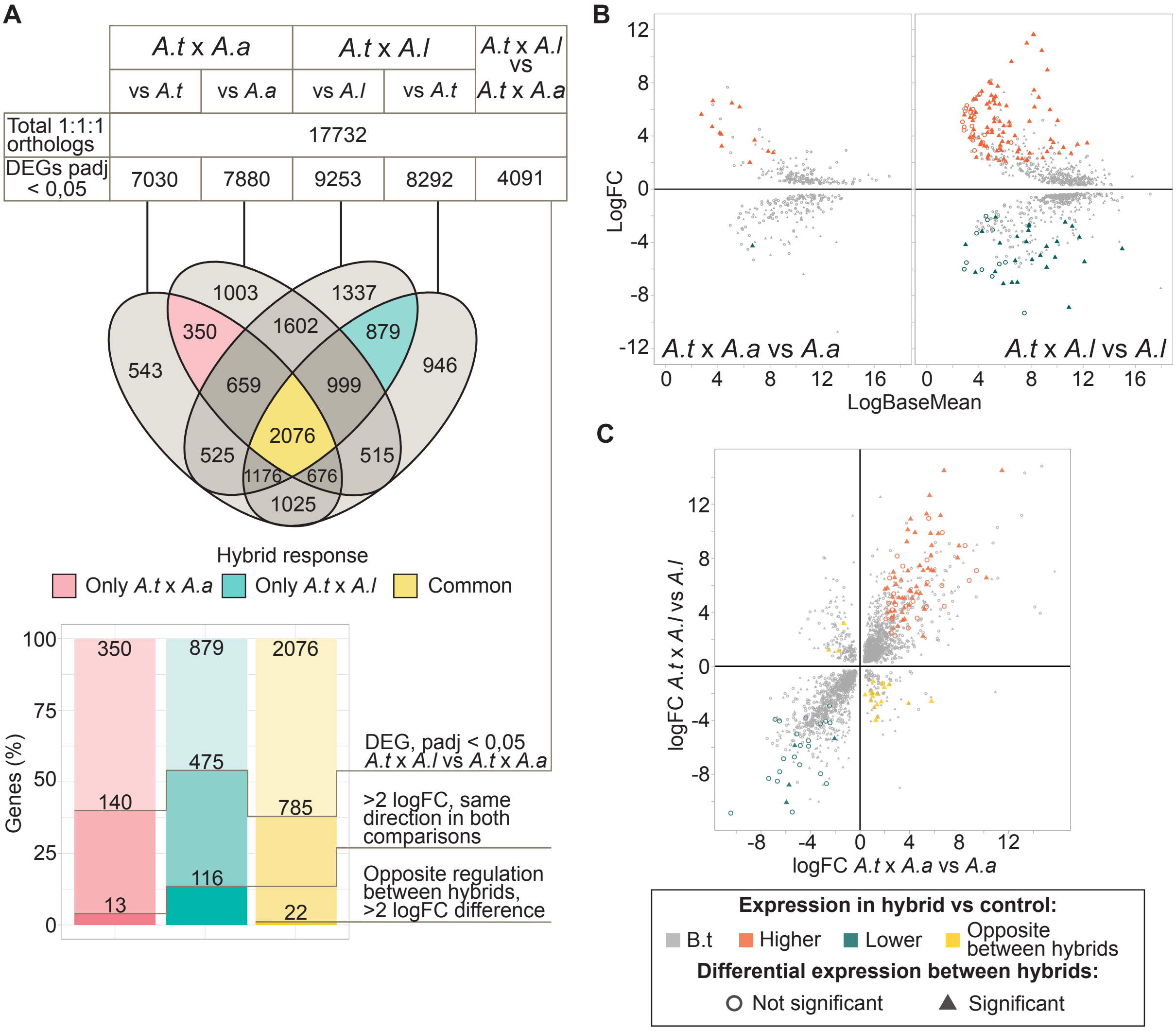



**SFigure 4 Hybrid response analysis.** A) A differential expression analysis using DESeq2 was performed between each hybrid and its respective parents, as well as between the two parents. Only genes with a 1:1:1 orthologous relationship between the three involved species were selected for further analysis, a total of 17732 genes. Significantly differentially expressed genes (DEGs; adjusted p-value < 0.05) from each hybrid vs parent comparison were compared to identify three groups: DEGs uniquely regulated in *A.t* x *A.a* (pink), genes uniquely regulated in *A.t* x *A.l* (turquoise) and genes regulated in both hybrids (yellow). Two different filters were applied on the genes in these groups: significant differential expression between the two hybrids, and differential expression of at least 2 $\log_2$ fold change (logFC) with the same direction in both parental comparisons (pink and turquoise groups) or opposite regulation between the hybrids (yellow group). B) MA plots showing the fold-change differential expression (y-axis) between *A.t* x *A.a* and *A.a* for the 350 genes in the pink group (left) and *A.t* x *A.l* and *A.l* for the 879 genes in the turquoise group (right). The average expression ($\log_2$) is plotted on the x-axis. C) LogFC of *A.t* x *A.a* vs *A.a* (x-axis) and *A.t* x *A.l* vs *A.l* (y-axis) for the 2076 genes in the yellow group. In B and C: DEGs with a logFC of at least 2 (orange) or -2 (green) or oppositely regulated between the hybrids (yellow) in the plotted comparisons as well as comparisons with *A.t* (Figure 1) are marked. Genes not meeting these requirements are grey (B.t, below threshold). Genes also significant in the comparison between the two hybrids are triangles, while genes with an insignificant differential expression in this comparison are open circles. *A.t* = *A. thaliana*, *A.a* = *A. arenosa*, *A.l* = *A. lyrata*.

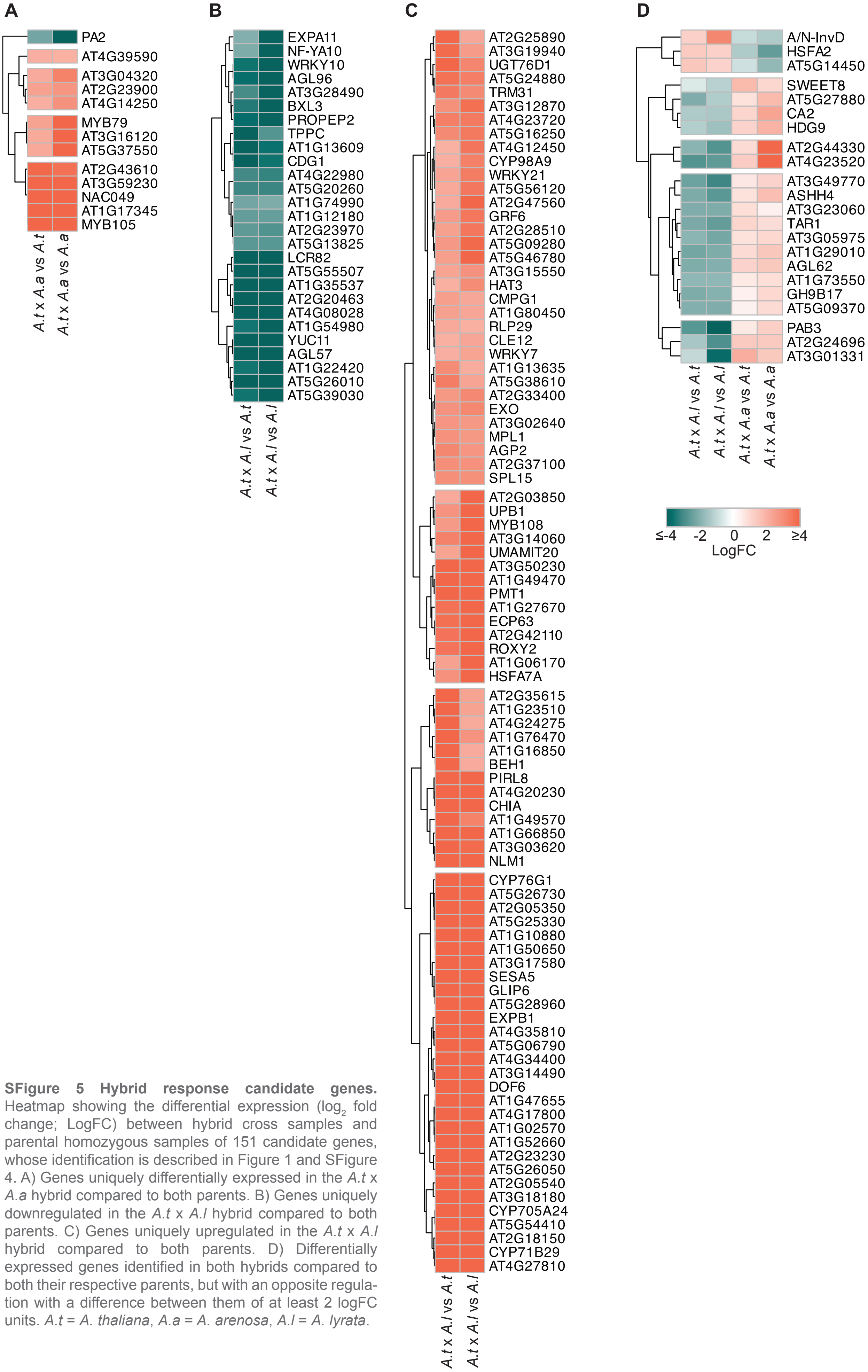


**SFigure 5 Hybrid response candidate genes.** Heatmap showing the differential expression ($\log_2$ fold change; LogFC) between hybrid cross samples and parental homozygous samples of 151 candidate genes, whose identification is described in Figure 1 and SFigure 4. A) Genes uniquely differentially expressed in the *A.t* x *A.a* hybrid compared to both parents. B) Genes uniquely downregulated in the *A.t* x *A.l* hybrid compared to both parents. C) Genes uniquely upregulated in the *A.t* x *A.l* hybrid compared to both parents. D) Differentially expressed genes identified in both hybrids compared to both their respective parents, but with an opposite regulation with a difference between them of at least 2 logFC units. *A.t* = *A. thaliana*, *A.a* = *A. arenosa*, *A.l* = *A. lyrata*.

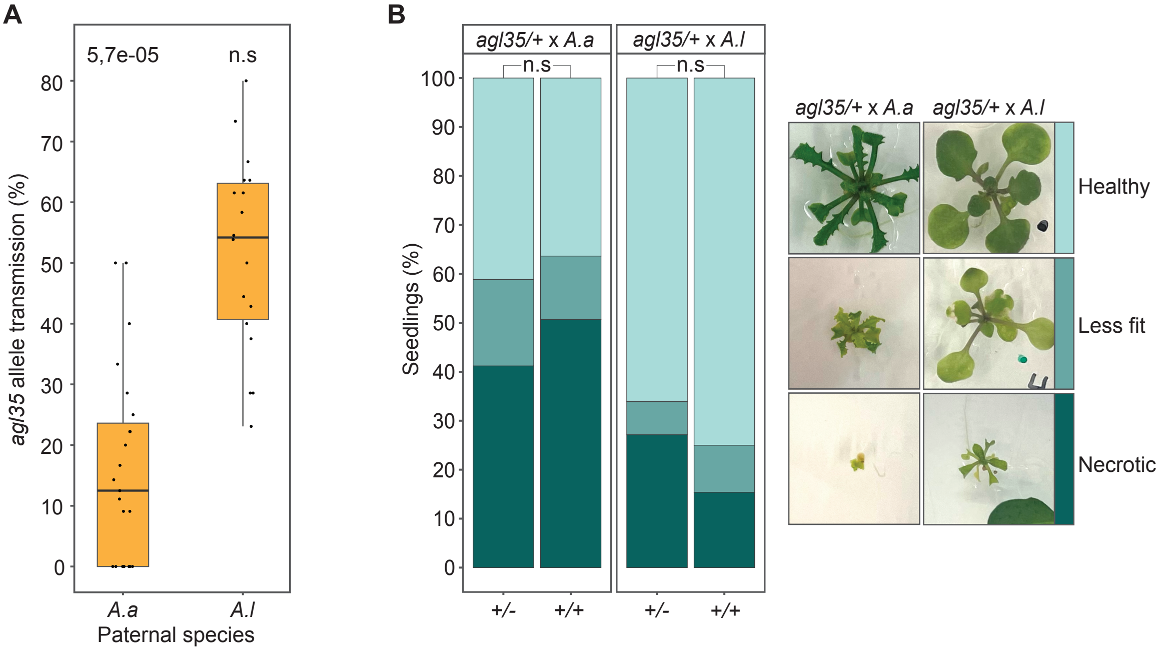


**SFigure 6 *agl35-1* transmission is perturbed in *A.t* x *A.a* F1 hybrids, and has no effect on the fitness of germinating seedlings.** A) When crossing *A. thaliana* (*A.t*) with a heterozygous *agl35-1* background to *A. arenosa* (*A.a*), the germinating F1 hybrids show a significant reduction in transmission of the mutated allele compared to the 50 % expectation. Using the same mutant as the mother in a cross to *A. lyrata* (*A.l*) however shows no deviation from the expected transmission frequency of *agl35-1*. B) Germinating seedlings were scored after three to four weeks on MS-2, and no significant difference between mutant F1 hybrids and WT F1 hybrids was observed in either cross. In general, the *agl35/+* x *A.l* seedlings were bigger compared to *agl35/+* x *A.a*. Statistics were performed according to the Wilcoxon rank sum test on means (A) and the Fisher’s exact test on distribution of scores (B). n.s, not significant, p-value > 0.05.

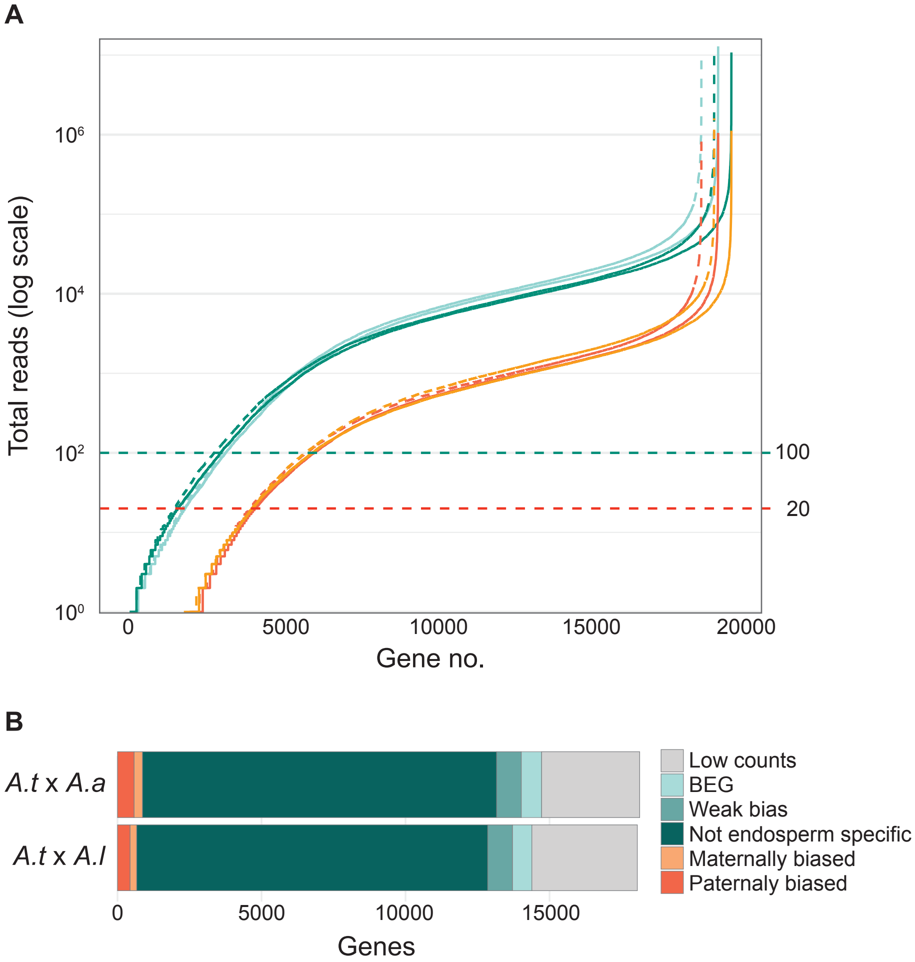


**SFigure 7 Thresholds for gene inclusion and labelling of parental biases.** A) Reads from homozygous samples were mapped to combined hybrid reference genomes: A. arenosa samples were mapped to *A. thaliana* x *A. arenosa* (*A.t* x *A.a*) hybrid genome, *A. lyrata* samples were mapped to *A. thaliana* x *A. lyrata* (*A.t* x *A.l*) hybrid genome, and *A. thaliana* samples were mapped to both. Genes were scored on the total number of mapped reads within each cross (blue) and lowest read count within a replicate (orange), and plotted lowest to highest by score. Genes with a score below 1 were not plotted. Thresholds were set right below the first elbow of each curve: minimum 100 total reads, and minimum 20 reads per replicate. Lightest colored curves: *A. thaliana* mapped to *A.t* x *A.a* (solid) and *A.t* x *A.a* (dashed). Brightest colored curves: *A. arenosa* (solid) and *A. lyrata* (dashed) mapped to their respective hybrid genomes. B) After running limma, all genes with read counts below the set thresholds were labelled “Low counts”, “BEG” (Biparentally expressed gene) was defined as insignificant (adjusted p-value > 0.05) bias between -0.5 and 0.5 $log_2$ fold change, “Weak bias” were genes with an insignificant difference, but with a higher log fold change than defined for BEGs, or with a significant difference of up to 1 $log_2$ fold change. “Not endosperm specific” were all genes with a significant maternal bias (positive $log_2$fold change) that does not have at least an 8-fold enrichment in the endosperm. Of the remaining genes, “Maternally biased” had a significant positive $log_2$fold change of at least 1, while “Paternally biased” genes had a significant negative log fold change of at least -1

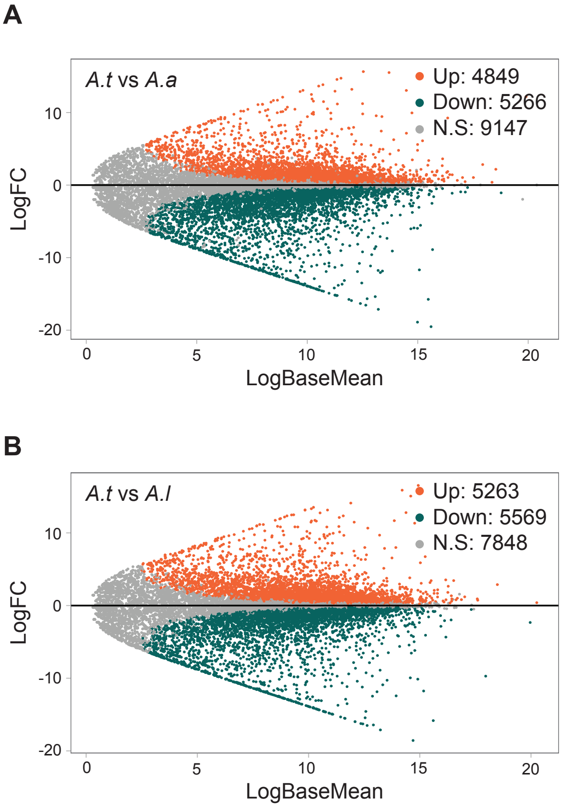


**SFigure 8 Differential gene expression between homozygous crosses.** Differential expression is shown as $\log_2$ fold change (logFC) on the y-axis, while the log transformed average expression (LogBaseMean) is on the x-axis. Significantly (adjusted p-value $< 0.05$) upregulated genes are marked orange, significantly downregulated are marked in green. Genes not significantly regulated are colored grey. *A.t* = *A. thaliana*, *A.a* = *A. arenosa*, *A.l* = *A. lyrata*. Comparisons shown are *A.t* x *A.t* vs *A.a* x *A.a* (A), and *A.t* x *A.t* vs *A.l* x *A.l* (B).

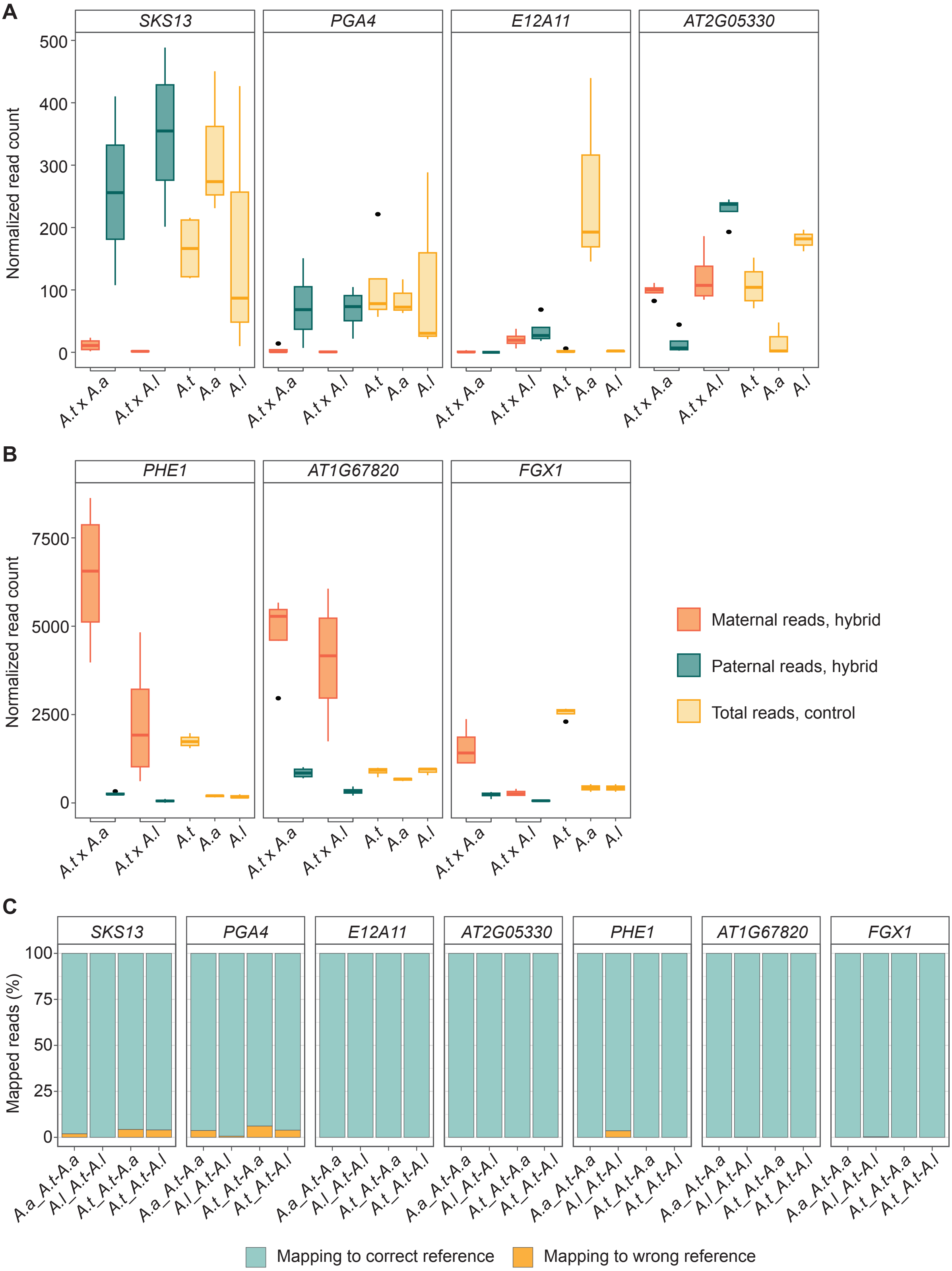


**SFigure 9 Inactivation and reactivation of alleles of published imprinted genes in hybrids**. A) Inactivation of the maternal allele of four previously reported maternally expressed genes (MEGs). *SKS13* is the only MEG to show total inactivation of the maternal allele in both hybrids without any significant difference in expression levels between the parental samples. In addition, *PGA4*, *E12A11* and *AT2G05330* are significantly biased genes without any significant expression difference in the parental species of the A.t x A.l hybrid. B) Previously reported paternally expressed genes (PEGs), showing reactivation of the maternal allele in *A.t* x *A.a*, also show the same trend in the *A.t* x *A.l* hybrid. The normalized read counts from all replicas within each cross are shown in A and B, with maternal (orange) and paternal (green) reads from both hybrids, and total reads for both orthologs (yellow) from all homozygous crosses. C) Percentage of reads mapping to the correct parental genome (blue) and wrong parental genome (yellow) for each gene in A and B. Labels state “samples mapped”_”reference hybrid genome”. *A.t = A. thaliana, A.a = A. arenosa, A.l = A. lyrata.*

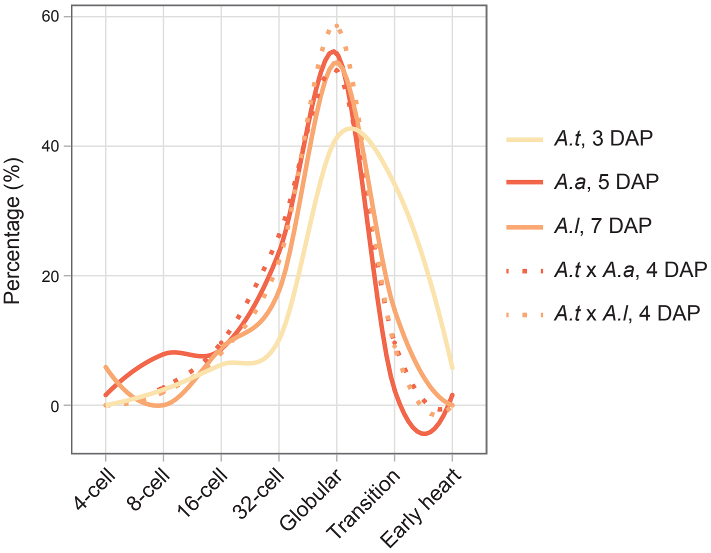


**SFigure 10 Embryo development staging on seeds developed at 26 $^oC$.** The percentage of seeds within different embryo developmental stages is shown for homozygous crosses and hybrid crosses, on the day after pollination (DAP) corresponding to the timepoint where the majority of seeds were in the globular embryo development stage. *A.t = A. thaliana, A.a = A. arenosa, A.l = A. lyrata.*

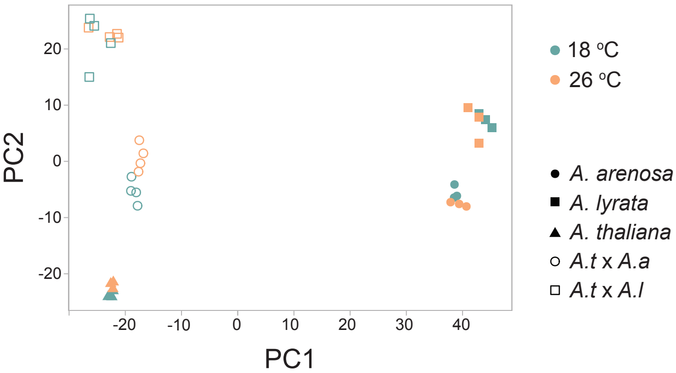


**SFigure 11 Principal component analysis of hybrid and homozygous samples developed at 18 and 26 °C.** Principal component analysis (PCA) based on gene expression shows alignment of samples from the same cross on both temperatures: 18 °C (green) and 26 °C (orange). The first principal component (PC1) explains 59 % of the variation, while the second principal component (PC2) explains 16 %. *A.t* = *A. thaliana*, *A.a* = *A. arenosa*, *A.l* = *A. lyrata*.

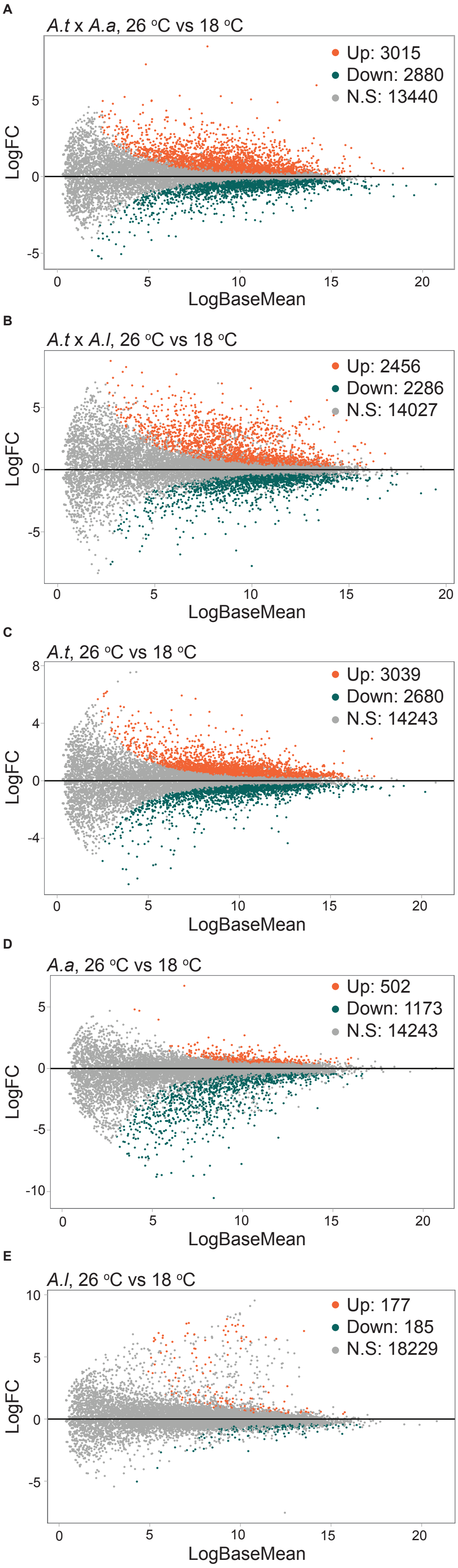


**SFigure 12 Differential expression between different crosses at 18 and 26 °C.** Differential expression is shown as $\log_2$ fold change (logFC) on the y-axis, while the $\log_2$ transformed average expression (LogBaseMean) is on the x-axis. Significantly (adjusted p-value < 0.05) upregulated genes are marked orange, significantly downregulated are marked in green. Genes not significantly regulated are colored grey. All comparisons are between seeds originating from the same cross, but developed in 18 vs 26 °C. *A.t = A. thaliana, A.a = A. arenosa, A.l = A. lyrata.* Comparisons shown are from crosses *A.t* x *A.a* (A)*, A.t* x *A.l* (B)*, A.t* x *A.t (C), A.a* x *A.a* (D) and *A.l* x *A.l* (E).

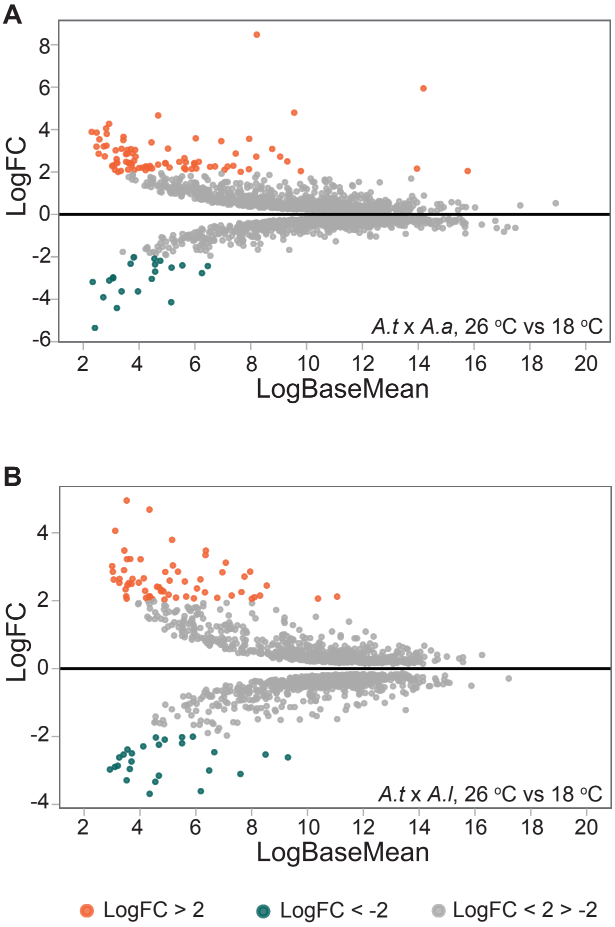


**SFigure 13 Temperature effect on gene expression unique to each hybrid.** In both MA-plots, differential expression between seeds developed at 26 and 18 °C within each cross are shown on the y-axis as $log_2$ fold change (LogFC), with the average expression ($log_2$) on the x-axis. Genes differentially expressed at least 2 $log_2$ fold up (orange) or down (green) are marked. A) Comparison of *A. thaliana* x *A. arenosa* at 26 vs 18 °C, 86 genes are expressed at least 2 $log_2$ fold higher at 26 °C, while 21 genes are expressed at least 2 $log_2$ fold lower at 26 °C. B) Comparison of *A. thaliana* x *A. lyrata* at 26 vs 18 °C, 62 genes are expressed at least 2 $log_2$ fold higher at 26 °C, while 26 genes are expressed at least 2 $log_2$ fold lower at 26 °C.

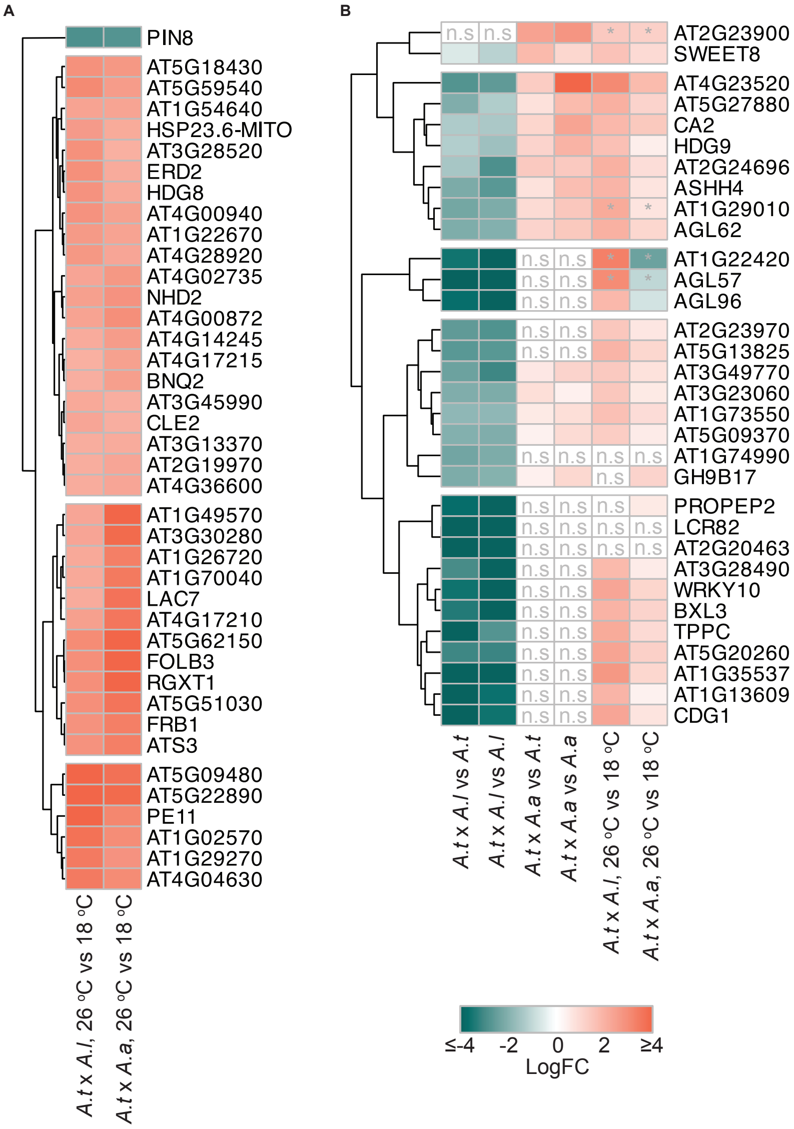



**SFigure 14 Temperature effect candidate genes.** Heatmaps showing the temperature effect on gene expression, measured by differential gene expression analysis between hybrid seeds developed at 26 and 18 °C. *A.t = A. thaliana, A.a = A. arenosa, A.l = A. lyrata*. A) A total of 40 genes are regulated in the same direction in the two hybrids between 26 and 18 °C at least 2 $\log_2$ fold change (logFC) in either direction: one gene is expressed higher at 18 °C in both hybrids, while 39 genes are expressed higher at 26 °C in both hybrids. B) Out of 32 endosperm specific hybrid response genes (Figure 2), 24 genes are expressed higher at 26 °C in both hybrids. Genes marked with asterisks also show differential expression of at least 1 logFC between the two temperatures in one or more of the parental comparisons. The four leftmost columns show logFC between hybrid and their respective parents at 18 °C as presented in fig. 2, while the two last columns show logFC between 26 °C and 18 °C for each hybrid.

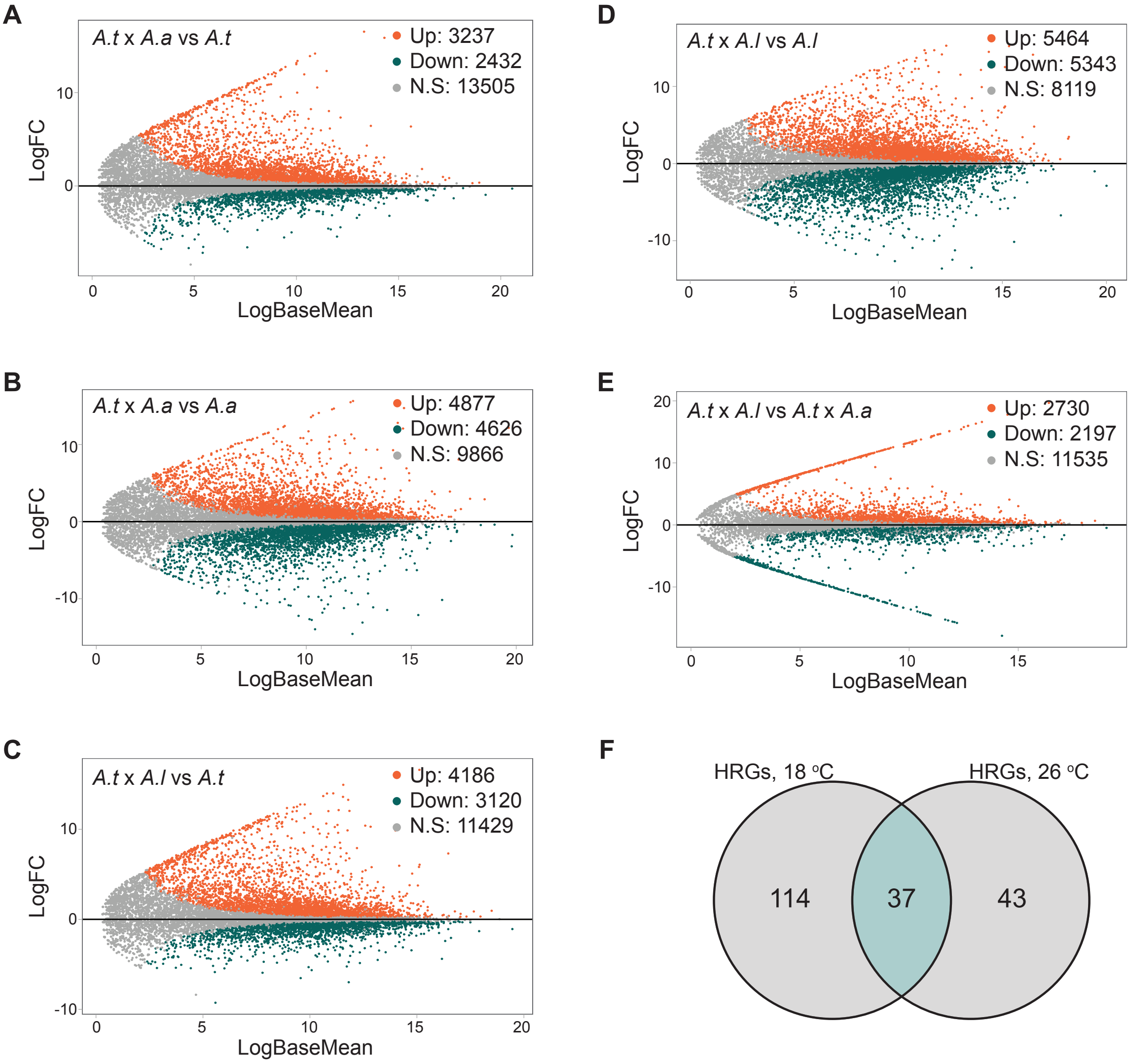


**SFigure 15 Differential expression between hybrids and their respective parents, and between different hybrids developed at 26 °C.** Differential expression is shown as $\log_2$ fold change (logFC) on the y-axis, while the $\log_2$ transformed average expression (LogBaseMean) is on the x-axis. Significantly (adjusted p-value $< 0.05$) upregulated genes are marked orange, significantly downregulated are marked in green. Genes not significantly regulated are colored grey. *A.t = A. thaliana, A.a = A. arenosa, A.l = A. lyrata*. Comparisons shown are *A.t* x *A.a* vs *A.t* (A), *A.t* x *A.a* vs *A.a* (B), *A.t* x *A.l* vs *A.t* (C), *A.t* x *A.l* vs *A.l* (D) *and A.t* x *A.l* vs *A.t* x *A.a* (E). F) Venn diagram of hybrid response genes (HRGs) identified at 18 °C and at 26 °C using the same method. A total of 37 genes overlap between the two analyses.

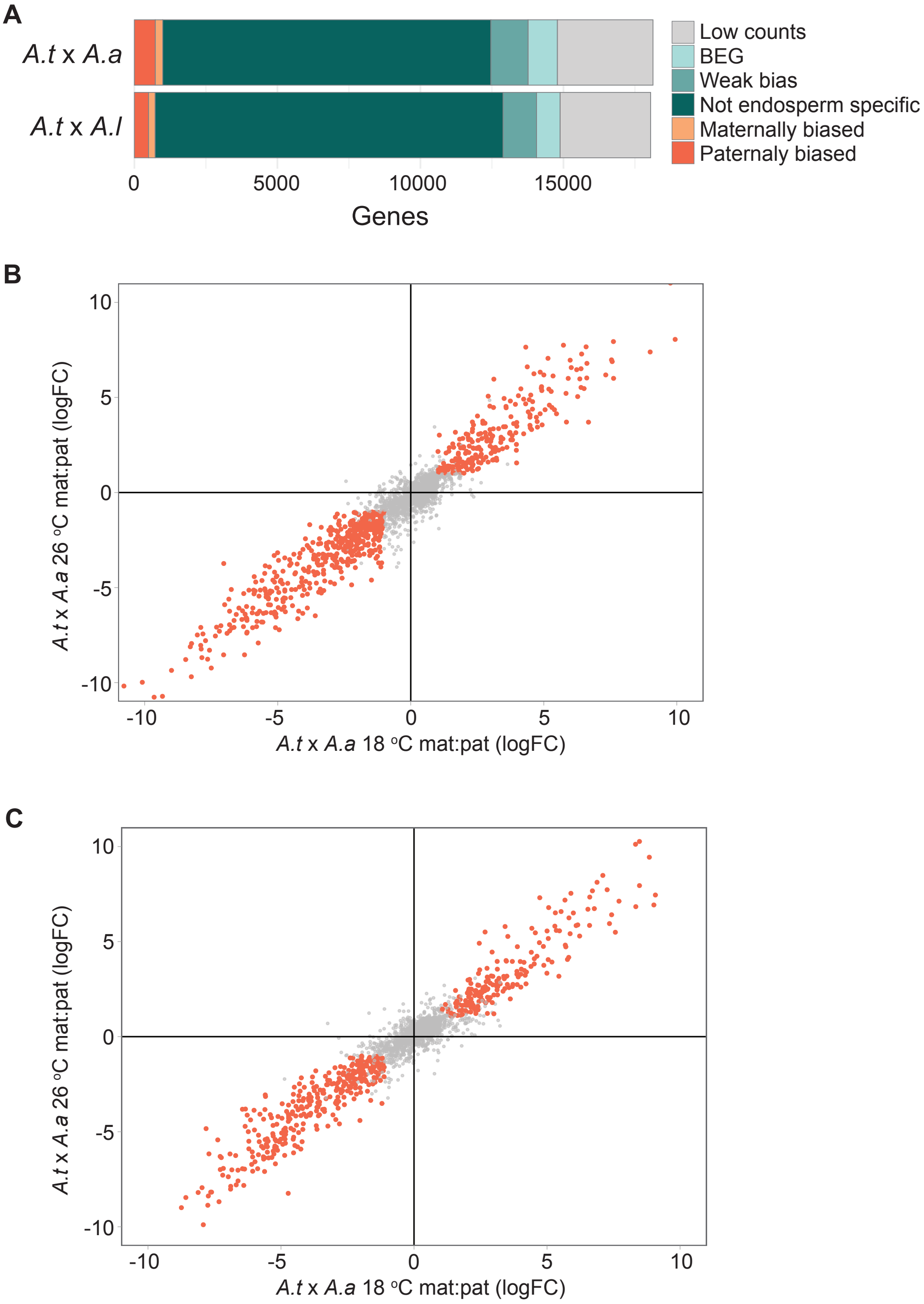


**SFigure 16 Parental bias in seeds developed at 26 °C compared to 18 °C.** A) Labelling of parentally biased genes. After running limma, all genes with read counts below the set thresholds (total mapped read count within the cross of minimum 100 reads, and minimum 20 mapped reads per replicate) were labelled “Low counts”, “Beg” (Biparentally expressed gene) was defined as insignificant (adjusted p-value > 0.05) bias between -0.5 and 0.5 $log_2$ fold change, “Weak bias” were genes with an insignificant difference, but with a higher $log_2$ fold change than defined for begs, or with a significant difference of up to 1 $log_2$ fold change. “Not endosperm specific” were all genes with a significant maternal bias (positive log fold change) that does not have at least an 8-fold enrichment in the endosperm. Of the remaining genes, “Maternally biased” had a significant positive $log_2$ fold change of at least 1, while “Paternally biased” genes had a significant negative $log_2$ fold change of at least -1. B) and C) shows comparisons of the parental bias of all genes expressed at 26 °C (y-axis) and 18 °C (x-axis): *A. thaliana* x *A. arenosa* (B) and *A. thaliana* x *A. lyrata* (C). The parental bias is shown for each gene with the $log_2$fold difference in expression of the maternal and paternal ortholog, where a positive log fold change means maternal bias, while a negative log fold change is paternal bias. Genes labelled “Maternally biased” or “Paternally biased” in either temperature dataset are colored orange.
